# A *Lactobacillus crispatus*–dominated microbiota protects vaginal epithelial cells from *Candida albicans*-induced damage *in vitro*

**DOI:** 10.64898/2026.12.01.770705

**Authors:** Luca Spaggiari, Natalia Pedretti, Andrea Ardizzoni, Giuseppina Campisciano, Karin Sossi, Nunzia Zanotta, Gursimran K. Dhillon, Joel H. Graber, Celeste Nobrega, Jeremy H. Fuqua, Patrizia Messi, Carla Sabia, Ramona Iseppi, Francesco De Seta, Claudia Monari, Manola Comar, Robert T. Wheeler, Eva Pericolini

## Abstract

The vaginal microbiota plays a central role in shaping susceptibility to vulvovaginal candidiasis, yet the functional contribution of distinct *Lactobacillus*-dominated Community State Types (CSTs) remains incompletely understood. Here, we developed artificial human vaginal microbiota (aHVMs) modeling major *Lactobacillus*-dominated CSTs to investigate their impact on *Candida albicans* pathogenicity and epithelial responses *in vitro*. Using a vaginal epithelial infection model, we found that protection against *C. albicans*-induced epithelial damage was not a general feature of *Lactobacillus*-dominated communities, but was most robustly and consistently associated with the *Lactobacillus crispatus*-dominated CST I. This protective effect extended across multiple clinical *C. albicans* isolates and was reproduced by *L. crispatus* alone, without direct inhibition of fungal growth or adhesion. CST-dependent differences were also observed in the modulation of epithelial immune responses, further highlighting the functional heterogeneity of *Lactobacillus*-dominated communities. Short-term exposure to *L. crispatus* inhibited fungal filamentation, whereas prolonged exposure to an *L. crispatus*-conditioned, host-free environment induced broad transcriptional remodeling involving cell-cycle and DNA-damage response pathways, sterol metabolism, and iron homeostasis. Finally, human-derived CST I samples largely recapitulated the epithelial protective phenotype observed with the artificial microbiota, despite inter-individual variability. Overall, our findings demonstrate that *Lactobacillus*-dominated vaginal communities are not functionally equivalent and identify *L. crispatus*-dominated microbiota as the most consistently protective configuration against *C. albicans*-induced epithelial damage, while supporting CST-based artificial microbiota as a valuable experimental model for dissecting vaginal host-microbiota-fungus interactions.

**IMPORTANCE:** *Lactobacillus*-dominated vaginal microbiota is generally considered a hallmark of vaginal health, but whether different *Lactobacillus*-dominated communities are functionally equivalent in protecting against fungal infection remains poorly understood. Here, by using an artificial vaginal microbiota model that mirrors Community State Types physiological vaginal microbiota, we show that their capacity to counteract *Candida albicans* infection *in vitro* differs substantially. Indeed, *Lactobacillus crispatus*-dominated microbiota provide the most consistent protection against *C. albicans*-induced epithelial damage. Importantly, *L. crispatus* alone reproduced this protective effect, while also profoundly shaping fungal behavior and adaptation in a context-dependent manner. Notably, transcriptomic profiling suggests that prolonged exposure to *L. crispatus* induces replicative and/or genotoxic stress in *C. albicans*, as indicated by altered expression of genes involved in cell-cycle regulation, DNA metabolism, checkpoint signaling, and DNA repair. The protective activity of artificial vaginal microbiota CST I was largely recapitulated by human-derived CST I microbiota, supporting the biological relevance of the model. These findings demonstrate that microbial community composition translates into distinct functional outcomes during fungal challenge *in vitro* and provide an experimental model for dissecting vaginal microbiota-fungus-host interactions.

## INTRODUCTION

The vaginal niche is colonized by complex microbial communities that include beneficial microbes as well as opportunistic pathogens (1). In a healthy state, a mutualistic balance is established in which resident microbes exploit host-derived nutrients while contributing to colonization resistance and mucosal homeostasis. In the majority of women, *Lactobacillus* species dominate the bacterial microbiota and are widely associated with vaginal health (2). In parallel with other bacterial communities, the vaginal ecosystem also includes fungal members, among which *Candida albicans* is frequently detected and represents a major component of the vaginal mycobiome (3). While *C. albicans* can persist as a commensal, disruptions of mucosal and microbial homeostasis can favor its pathogenic transition and contribute to vulvovaginal candidiasis (VVC) onset (4). A key framework to describe inter-individual variation in vaginal bacterial communities is the classification into Community State Types (CSTs) described by Ravel and colleagues (5). In this scheme, *Lactobacillus*-dominated CSTs are typically characterized by the predominance of a single species, including CST I (*L. crispatus*), CST II (*L. gasseri*), CST III (*L. iners*), and CST V (*L. jensenii*), whereas CST IV encompasses more heterogeneous communities with reduced *Lactobacillus* abundance (6, 7). CST I is commonly associated with vaginal health, whereas CST III has been linked to increased susceptibility to dysbiosis and adverse outcomes, highlighting that different *Lactobacillus*-dominated microbiota are not functionally equivalent (8–10).

*In vitro* experiments suggest that some lactobacilli can antagonize *C. albicans* directly and limit its ability to damage epithelial cells, but to date this has not been put into the context of actual vaginal microbial communities and disease propensity (11–13). Furthermore, few studies have compared the activities of different *Lactobacillus* species and a range of clinically relevant isolates. Thus, despite extensive descriptive data on CST composition and some mechanistic data on *in vitro* interactions, a major gap remains in establishing experimental models that reproduce CST-based microbiota and enable controlled, head-to-head testing of how distinct *Lactobacillus*-dominated communities shape *C. albicans* behavior and epithelial responses.

While animal models provide important insights, species-specific differences in vaginal physiology and microbial composition limit their ability to recapitulate *Lactobacillus*-dominated human vaginal communities; on the other hand, experimental manipulation of vaginal microbiota in humans remains constrained (14). One particularly difficult question is whether differences among community state types reflect intrinsic microbial interactions and/or host-associated effects. To disentangle these components, experimental approaches that allow controlled manipulation of community composition while enabling parallel analysis of host-associated and host-free interaction contexts could represent a pivotal advance in the host-pathogen interaction research field.

In this study, we developed artificial human vaginal microbiota recapitulating the composition of major *Lactobacillus*-dominated Community State Types (CSTs) and used them to investigate how distinct vaginal microbial configurations influence *C. albicans* pathogenicity and epithelial responses *in vitro*. By integrating a CST-based artificial microbiota with a vaginal epithelial infection model, we compared the functional effects of distinct *Lactobacillus*-dominated communities and identified *L. crispatus* as a major determinant of CST I-mediated epithelial protection. We then investigated how *C. albicans* adapts to prolonged exposure to an *L. crispatus*-conditioned environment in the absence of host cells, allowing us to examine fungal responses across distinct interaction contexts and over time. Finally, key findings were evaluated using human-derived CST I samples to assess whether the protective phenotype observed with the artificial microbiota was recapitulated by human-derived vaginal microbial communities.

## RESULTS

### Development of an *in vitro* artificial human vaginal microbiota

To recreate the composition of a healthy vaginal microbiota *in vitro*, we generated four artificial human vaginal microbiotas (aHVMs) dominated by *Lactobacillus* species. These artificial microbiotas were designed to closely replicate the lactobacilli abundance described in healthy women by Ravel et al. (5). Each aHVM was formulated by combining four key vaginal *Lactobacillus* species - *L. crispatus*, *L. gasseri*, *L. iners*, and *L. jensenii* - in proportions that mirror their relative abundance within the respective Community State Types (CSTs) identified in clinical samples, as described by Ravel et al (Figure 1A, (5)). Specifically, we generated the artificial-CST I (aCST I) (*L. crispatus*-dominated), the aCST II (*L. gasseri*-dominated), the aCST III (*L. iners*-dominated), and the aCST V (*L. jensenii*-dominated) (Figure 1B) using commercially available strains. The CST IV, characterized by high taxonomic heterogeneity and a lack of *Lactobacillus* predominance, was excluded due to its inconsistent composition and variability across individuals. The relative lactobacilli abundances of each artificial microbiota, along with their clinical counterparts (taken from Ravel et al. 2011, (5)), are detailed in Figure S1.

**Figure 1:**
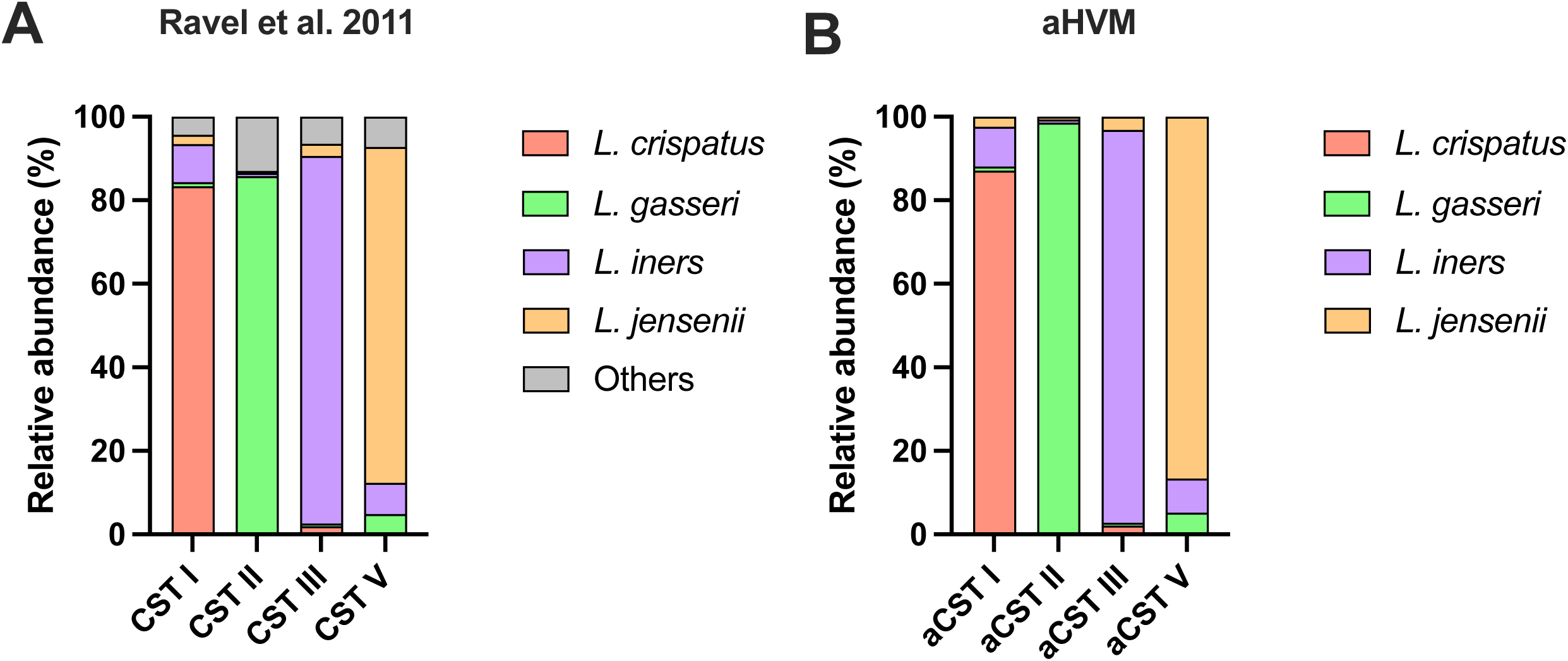
Artificial vaginal microbiota recapitulate *Lactobacillus*-dominated Community State Types. Relative abundance of *Lactobacillus* species in human-derived vaginal microbiota (HVM, left) and artificial human vaginal microbiota (aHVM, right). The specific percentages of *Lactobacillus* species in each CST and aCST are reported in Figure S1. Data for human-derived vaginal microbiota are from Ravel et al. (5).

### The aCST I reduces *C. albicans* pathogenicity, protects vaginal epithelial cells, and shapes epithelial immune responses

To assess the capacity of the aHVMs to affect *C. albicans* infection, we employed a well-established *in vitro* model of a vaginal epithelial cell monolayer infected with *C. albicans* (15, 16). Prior to introducing the aHVMs into the infection model, we confirmed the epithelial tolerance of the four ATCC *Lactobacillus* strains at the concentrations used, ensuring no cytotoxic effects (Figure S2A). Vaginal epithelial cells were then infected with the reference strain *C. albicans* SC5314, either alone or in co-incubation with the different aHVMs, for 24 h. Epithelial damage was quantified by measuring lactate dehydrogenase (LDH) release into the culture medium. While infection with *C. albicans* alone resulted in extensive epithelial disruption, co-infection with aCST I, aCST II, or aCST III significantly reduced cell damage, with aCST I showing the strongest protective effect - achieving a mean damage reduction of 81.5% (Figure 2A).

**Figure 2:**
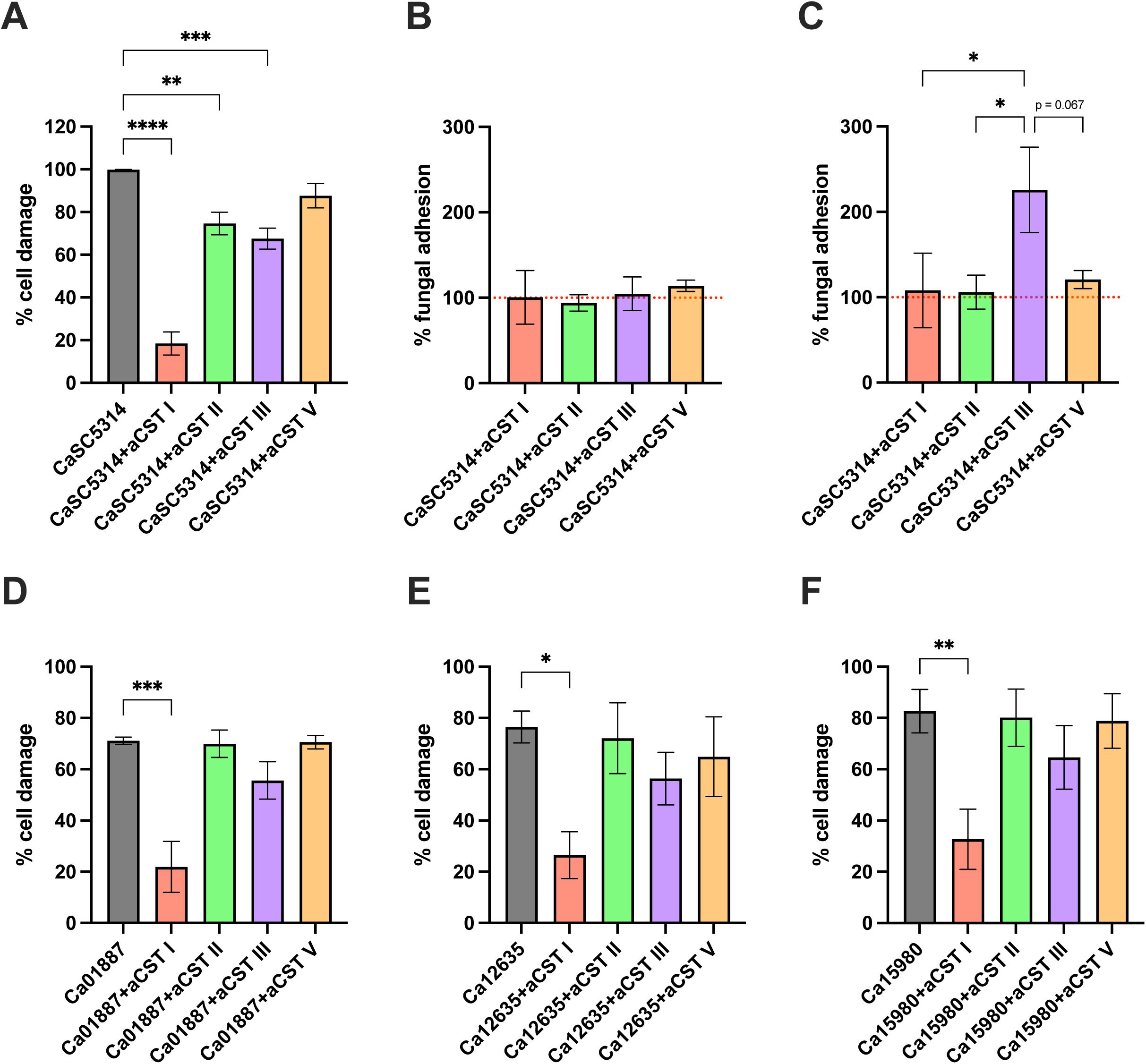
A *Lactobacillus crispatus*–dominated artificial vaginal microbiota protects epithelial cells without affecting *Candida albicans* adhesion. (**A**) Vaginal epithelial cell damage induced by *C. albicans* SC5314 after 24 h of infection, measured by LDH release in the culture medium. Data represent the mean percentage of cell damage ± SEM from three independent experiments. (**B–C**) Effect of aHVMs on fungal adhesion to vaginal epithelial cells. (**B**) Simultaneous co-incubation of epithelial cells with *C. albicans* and aHVMs for 2 h. (**C**) Epithelial cells were pre-colonized with aHVMs for 22 h prior to a 2-h fungal infection. Adherent fungi were quantified after epithelial cell lysis. Adhesion values are expressed relative to fungal infection in the absence of bacteria (set to 100%, red lines). Data represent the mean ± SEM of triplicate samples from three independent experiments. Statistical analyses were performed using one-way ANOVA with Fisher’s LSD multiple comparisons test. *p<0.05; **p<0.01; ***p<0.001; ****p<0.0001. Protection by aCST I against epithelial damage is conserved across clinical *Candida albicans* isolates. Three VVC-associated fungal strains were evaluated: Ca01887 (**D**), Ca12635 (**E**), and Ca15980 (**F**). Cell damage was detected after 24 h of infection by measuring LDH released in the culture medium. Graphs show three independent experiments’ mean % of cell damage ± SEM. Statistical analysis of normally distributed data (Ca01887 and Ca12635) was performed by the one-way ANOVA followed by the uncorrected Fisher’s LSD multiple comparisons test. Data without Gaussian distribution (Ca15980) were analyzed by the Kruskal-Wallis test followed by the uncorrected Dunn’s multiple comparisons test. *p < 0.05; **p < 0.01; ***p < 0.001.

Adhesion to epithelial surfaces represents a critical early step in *C. albicans* mucosal colonization and infection, allowing stable interaction with host cells and preceding subsequent invasion and epithelial damage (17). We therefore investigated whether the reduced epithelial damage observed in the presence of aHVMs could be associated with an impaired ability of *C. albicans* to adhere to vaginal epithelial cells. In a first protocol, cells were co-infected with *C. albicans* SC5314 and aHVMs for 2 h; in this setup, none of the aHVMs significantly altered fungal adhesion (Figure 2B). In a second protocol, vaginal epithelial cells were pre-colonized with aHVMs for 22 h prior to 2 h of fungal infection. Interestingly, while aCST I, aCST II, and aCST V had no effect, pre-colonization with aCST III led to a significant increase in *C. albicans* adhesion as compared to aCST I, aCST II, and aCST V (Figure 2C).

To determine if the protective effect of aHVMs against *C. albicans* extended beyond the SC5314 reference strain, the cell damage assay was repeated using three clinical *C. albicans* isolates obtained by vaginal swabs of VVC patients, already part of our library of vaginal clinical isolates (Ca01887, Ca12635 and Ca15980). Consistent with prior results, aCST I markedly impaired the ability of all three clinical strains to damage epithelial cells, whereas other aCSTs showed no significant protective effect (Figure 2D - F). Mean damage reductions induced by aCST I were 69.2% for Ca01887, 65.4% for Ca12635, and 60.4% for Ca15980. In the same experiments, cells incubated with aHVMs and not infected by the fungus confirmed that aHVMs alone caused negligible epithelial damage (Figure S2B).

To assess whether the reduced epithelial damage observed in the presence of *Lactobacillus*-dominated communities could be attributed to a direct inhibitory effect on fungal growth, *C. albicans* Ca01887 was co-cultured with individual *Lactobacillus* species or aCSTs. This clinical vaginal isolate was used for all subsequent experiments, unless otherwise specified. Fungal cells were incubated for 24 h in culture medium together with *Lactobacillus* spp. or aCSTs at concentrations comparable to those used in the epithelial infection model. Under these host-free co-culture conditions, no significant differences in *C. albicans* CFU were detected across experimental groups, including co-cultures with individual *Lactobacillus* species or aCSTs, compared to fungal monocultures (Figure 3A). These data indicate that neither individual *Lactobacillus* species nor aCSTs exert a direct fungistatic or fungicidal effect on *C. albicans* proliferation under the conditions tested.

**Figure 3:**
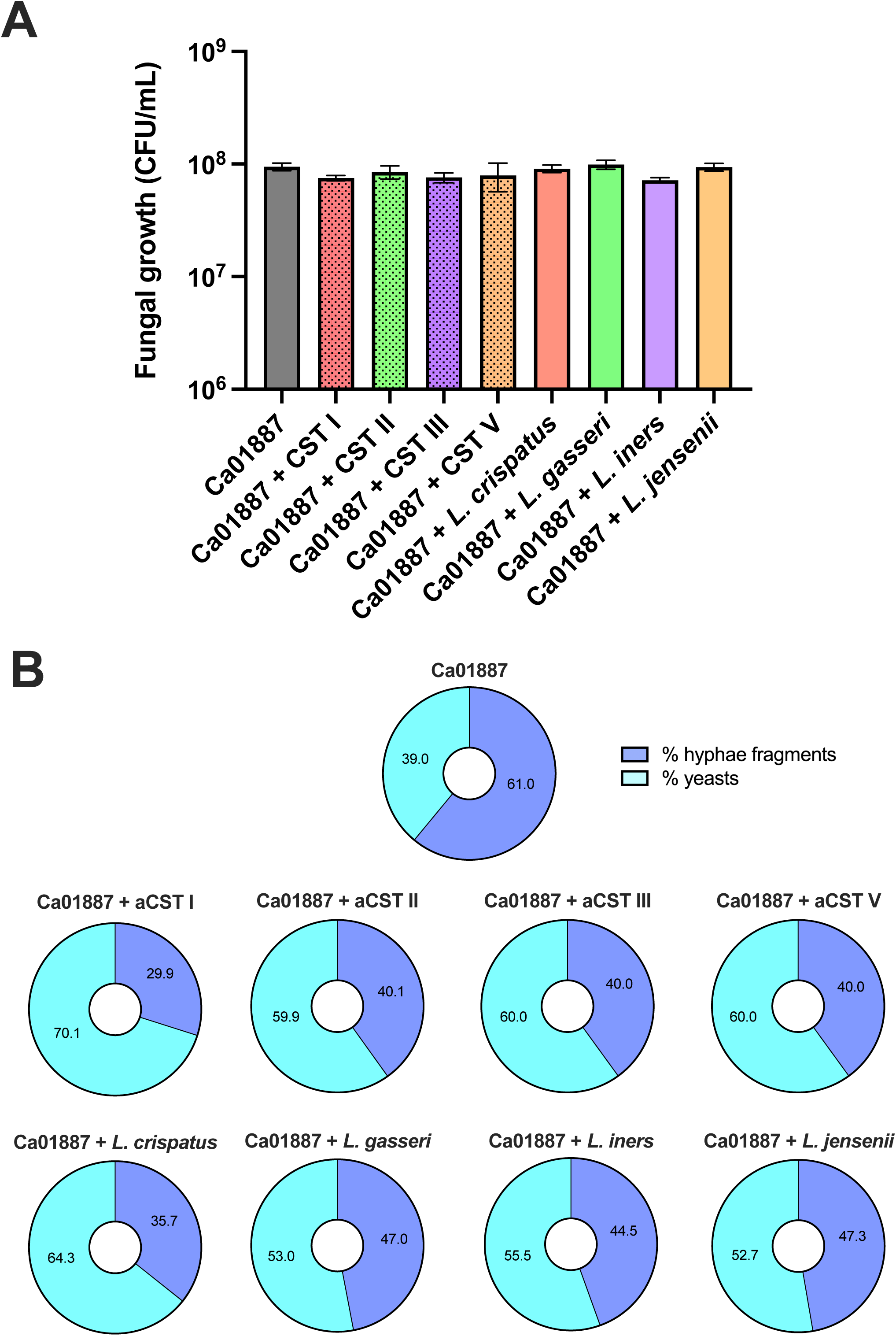
The aHVMs does not affect *C. albicans* proliferation and filamentation. (**A**) Colony-forming units (CFU/mL) of *C. albicans* Ca01887 after 24 h of co-culture with individual *Lactobacillus* species or artificial human vaginal microbiota (aHVMs) in the absence of epithelial cells. Fungal growth was quantified by plating serial dilutions on selective agar media. Data represent the mean ± SEM from three independent experiments. (**B**) Quantification of yeast and hyphal fragments after 4 h of co-culture at 37°C and 5% CO₂. Pie charts indicate the mean percentage of yeast and hyphal fragments in *C. albicans* 01887 monocultures and in co-culture with individual *Lactobacillus* species or aHVMs, based on three independent experiments.

Beyond fungal proliferation, the ability of *C. albicans* to undergo the yeast-to-hypha transition represents a major virulence-associated trait during mucosal infection. Hyphal growth promotes epithelial invasion and is coupled to the expression and delivery of hypha-associated virulence factors, including the peptide toxin candidalysin, a major determinant of epithelial damage (18). We therefore investigated whether vaginal *Lactobacillus* species and the corresponding aHVMs could modulate *C. albicans* morphogenesis during the early stages of direct microbial interaction. *C. albicans* was co-incubated simultaneously with either individual *Lactobacillus* species or the aHVMs, and hyphal formation was quantified after 4 h as the percentage of hyphal fragments. Under these conditions, both individual *Lactobacillus* species and aHVMs broadly inhibited hyphal formation, with the most pronounced effect again observed with aCST I (Figure 3B; Figure S3).

Vaginal epithelial cells are not merely a physical barrier to fungal invasion, but they actively participate in the local innate immune response to *C. albicans* by sensing fungal challenge and releasing inflammatory mediators and antimicrobial peptides. In particular, *C. albicans* infection can induce epithelial cytokine and chemokine responses that contribute to the inflammatory environment associated with vulvovaginal candidiasis (19). We therefore investigated whether the different *Lactobacillus*-dominated communities could modulate the epithelial immune response to fungal infection. To this end, we quantified IL-1*α*, IL-1β, IL-1 receptor antagonist (IL-1RA), IL-8, and β-defensin-2 (HBD2) concentrations in cell supernatants after infection with *C. albicans* 01887 alone or with the different aHVMs. After 24 h of infection, *C. albicans* challenge resulted in a significant increase of IL-1α secretion by vaginal epithelial cells. In contrast, no differences occurred with aCST I, aCST II, and aCST V. Interestingly, cells infected by the fungus in the presence of aCST III exhibited a significant gain of IL-1α production compared to cells challenged with *C. albicans* alone (Figure 4A). Conversely, the levels of IL-1β in the culture medium were negligible, and no significant changes were detected in cells infected by the fungus alone or in combination with the aHVMs (Figure 4B). Vaginal epithelial cells infected with *C. albicans* alone showed a marked production of IL-1RA. A significant reduction of IL-1RA production in cells infected by the fungus in the presence of the aCST I was observed. A significant reduction in IL-1RA was also detected with aCST III (Figure 4C). In addition, although the fungal infection did not stimulate IL-8 secretion by vaginal epithelial cells *per se*, co-infection with aCST I or aCST III significantly enhanced IL-8 release (Figure 4D). Finally, fungal infection triggered a marked increase in HBD2 production, which was reverted to baseline levels in the presence of aCST I, aCST III, and aCST V (Figure 4E).

**Figure 4:**
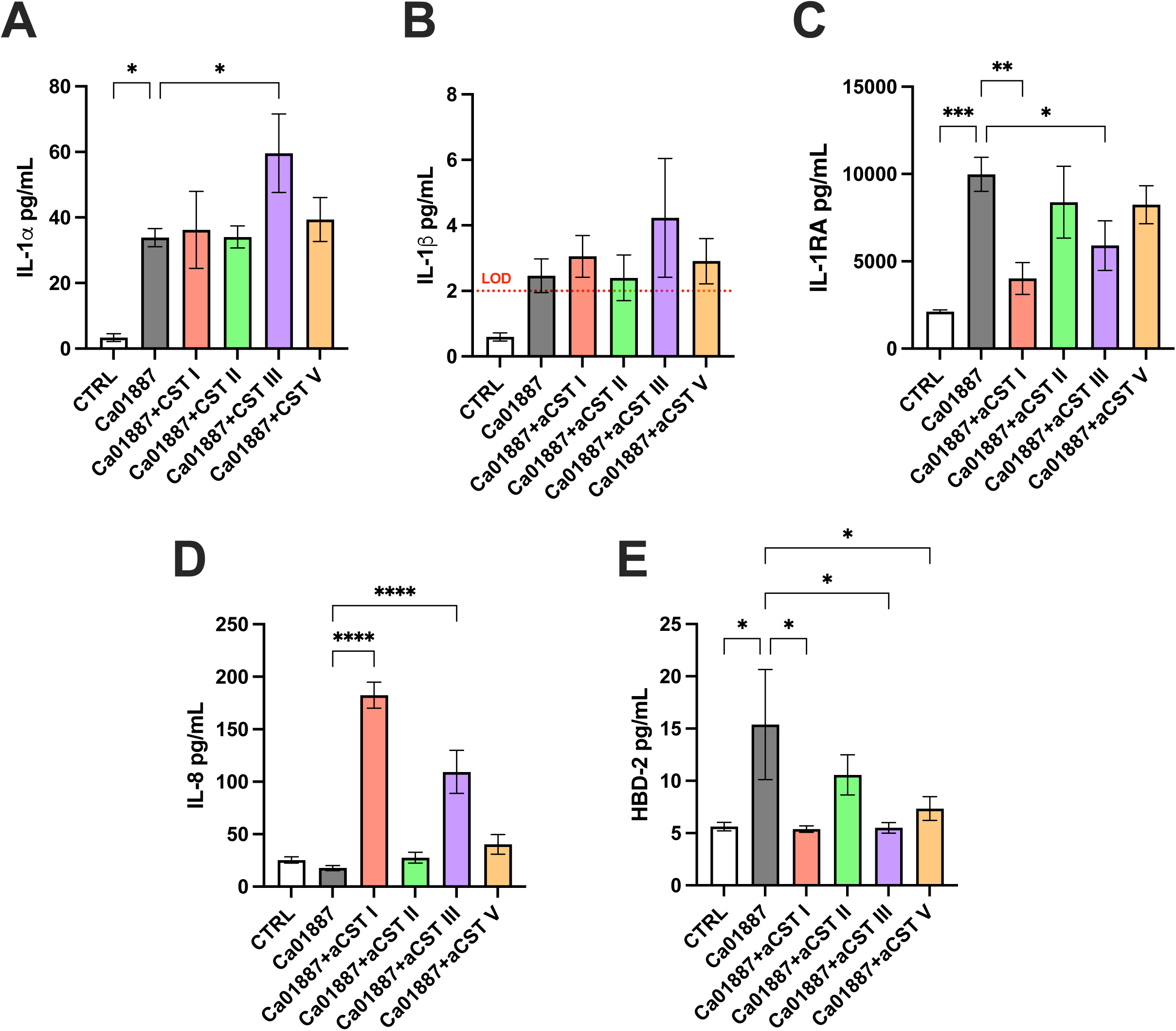
The aHVMs modulate epithelial immune responses during *Candida albicans* infection. Vaginal epithelial immune response was evaluated after 24 h of *C. albicans* 01887 infection in the presence or absence of aHVM. The IL-1α (**A**), IL-1β (**B**), IL-1RA (**C**), IL-8 (**D**), and HBD-2 (**E**) levels were quantified in the culture medium by employing commercial sandwich ELISA kits. LOD: limit of detection. Statistical analysis of normally distributed data (IL-1α, IL-1RA, IL-8, HBD-2) was performed by the One-Way ANOVA followed by the uncorrected Fisher’s LSD multiple comparisons test. Data without Gaussian distribution (IL-1β) were analyzed by the Kruskal-Wallis test followed by the uncorrected Dunn’s multiple comparisons test. *p < 0.05; **p < 0.01; ***p<0.001; ****p < 0.0001.

By analyzing the production of immune response mediators by vaginal epithelial cells colonized with the different aHVMs in the absence of fungal challenge, a significant increase in IL-1α and IL-1β levels was observed in the presence of aCST I. No modulation of these cytokines was detected under the other aCST conditions (Figure 5A-B). Notably, aCST I also induced a marked release of the anti-inflammatory mediator IL-1RA (Figure 5C). In contrast, colonization with aCST III resulted in a significant enhancement of IL-8 secretion by vaginal epithelial cells (Figure 5D). No differences in HBD2 production were observed among the experimental conditions (Figure 5E).

**Figure 5:**
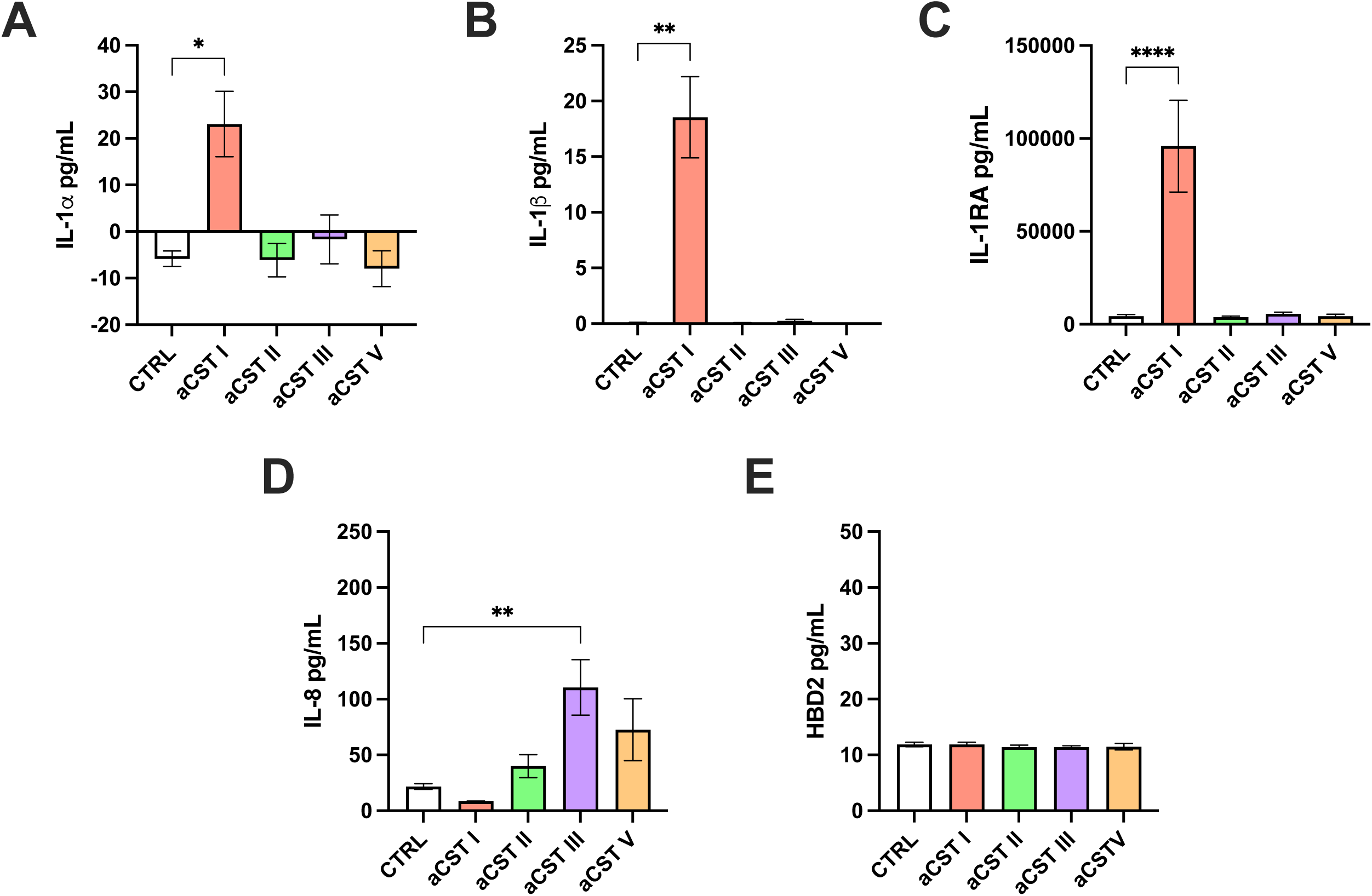
Basal epithelial immune responses to aHVMs in the absence of fungal infection. Immune response mediators secreted by vaginal epithelial cells were quantified after 24 h of aHVM colonization. The IL-1α (**A**), IL-1β (**B**), IL-1RA (**C**), IL-8 (**D**), and HBD-2 (**E**) levels were quantified in the culture medium by employing commercial sandwich ELISA kits. Statistical analysis of normally distributed data (IL-1RA, IL-8) was performed by the One-Way ANOVA followed by the uncorrected Fisher’s LSD multiple comparisons test. Data without Gaussian distribution (IL-1α, IL-1β) were analyzed by the Kruskal-Wallis test followed by the uncorrected Dunn’s multiple comparisons test. *p < 0.05; **p < 0.01; ***p < 0.001.

### *L. crispatus* reshapes cell-cycle, DNA repair, and metabolic programs in *C. albicans*

To determine whether *L. crispatus* was the only required driver for the protective effect, we repeated the epithelial damage assay comparing aCST I with *L. crispatus* alone. *L. crispatus* was sufficient to reproduce the protective effect of aCST I, indicating that, under our experimental conditions, this species represents the major determinant of aCST I-mediated epithelial protection (Figure 6A). Based on this observation, we investigated how *C. albicans* adapts to an environment previously conditioned by *L. crispatus* in the absence of host cells. *L. crispatus* was cultured for 24 h before the addition of *C. albicans*, whereas control fungal cultures were grown in parallel without *L. crispatus*. This experimental setting was designed to capture the prolonged adaptation of *C. albicans* to an established *L. crispatus*-conditioned microenvironment, rather than the early interactions occurring during simultaneous bacterial-fungal co-incubation.

**Figure 6:**
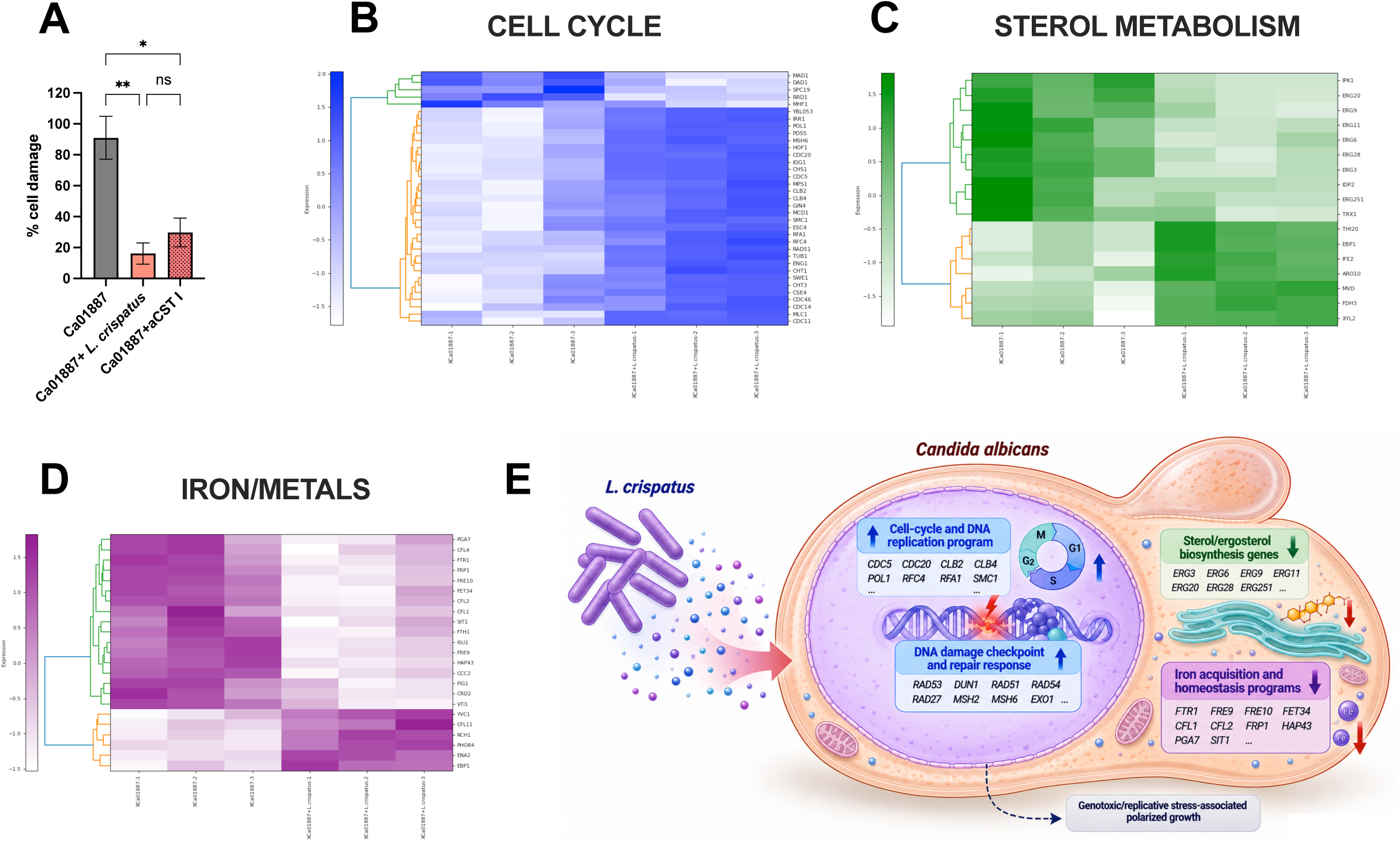
*Lactobacillus crispatus* recapitulates aCST I-mediated epithelial protection and induces extensive transcriptional remodeling in *Candida albicans*. (**A**) Vaginal epithelial cell damage induced by *C. albicans* 01887 after 24 h of infection in the presence of either *L. crispatus* alone or the corresponding aCST I. Cell damage was quantified by LDH release in the culture medium. Data represent the mean percentage of cell damage ± SEM from three independent experiments. (**B–D**) Differential gene expression analysis of *C. albicans* following 24 h co-culture in an *L. crispatus*-conditioned, host cell-free environment compared with fungal monoculture. Heatmaps show log₂ fold changes of selected genes associated with (**B**) cell-cycle regulation, DNA replication, chromosome segregation, and DNA-damage checkpoint/repair pathways; (**C**) sterol metabolism and ergosterol biosynthesis; and (**D**) iron acquisition and homeostasis. (**E**) Schematic summary of the major transcriptional changes observed in *C. albicans* following prolonged exposure to the *L. crispatus*.

RNA-seq analysis revealed extensive transcriptional remodeling of *C. albicans* following prolonged exposure to the *L. crispatus*-conditioned environment. Among the most prominent transcriptional signatures was a coordinated modulation of genes associated with cell-cycle progression and DNA metabolism (Figure 6B). Genes displaying increased expression included multiple regulators and structural components involved in different aspects of cell-cycle progression, chromosome replication and segregation, such as *CDC5, CDC11, CDC14, CDC20, CDC46, CLB2, CLB4, MCD1, POL1, RFC4, RFA1, SMC,* and *SWE1*. Collectively, this transcriptional pattern indicated a marked perturbation of cell-cycle-associated processes in *C. albicans* exposed to the *L. crispatus*-conditioned environment.

In addition, cell-cycle transcriptional remodeling was accompanied by the increased expression of several genes involved in DNA-damage checkpoint signaling and DNA repair. In particular, *RAD53* and *DUN1*, encoding conserved effector kinases of the *C. albicans* DNA-damage checkpoint, were upregulated (log_2_-fold changes of 1.02 and 1.35, respectively). Rad53 and Dun1 have previously been implicated in the response of *C. albicans* to genotoxic stress, maintenance of genome integrity and regulation of cell-cycle responses (20, 21). Consistent with this observation, several additional DNA-repair genes were transcriptionally induced, including *RAD51* (log_2_-FC 1.58), *RAD54* (1.01), *RAD27* (1.47), *MSH2* (1.30), *MSH6* (2.29), and *EXO1* (1.46) (Table 1). Functional annotation of DNA damage checkpoint and repair processes was based on previously characterized pathways in *C. albicans* (21).

**Table 1:** Differential expression of selected genes involved in DNA damage checkpoint signaling and DNA repair in *C. albicans* following prolonged exposure to the *L. crispatus*-conditioned environment. Log_2_-fold-change (Log2 FC) values represent gene expression changes relative to *C. albicans* grown in unconditioned medium.

| **Gene** | **Function** | **Log2 FC** | **Expression** |
|---|---|---|---|
| RAD51 | Homologous recombination | 1.58 | **UP REG.** |
| RAD53 | Kinase involved in the DNA damage response | 1.02 | **UP REG.** |
| RAD54 | Double-strand DNA break repair | 1.01 | **UP REG.** |
| RAD6 | Post-replication DNA repair | -1.2 | **DOWN REG.** |
| RAD27 | Okazaki fragment processing and DNA repair | 1.47 | **UP REG.** |
| MSH2 | DNA mismatches binding and DNA repair pathways activation | 1.3 | **UP REG.** |
| MSH6 | Repair of base-pair mismatches and insertion/deletion errors | 2.29 | **UP REG.** |
| EXO1 | Recombination and mismatch repair | 1.46 | **UP REG.** |

Together, rather than demonstrating DNA damage *per se*, these findings identify a transcriptional signature consistent with engagement of DNA-damage checkpoint and repair pathways during prolonged exposure to the *L. crispatus*-conditioned environment.

In parallel with the induction of cell-cycle and DNA-repair-associated programs, RNA-seq analysis revealed a distinct reduction in the expression of genes involved in sterol metabolism (Figure 6C). This included several components of the ergosterol biosynthetic pathway, such as *ERG3, ERG6, ERG9, ERG11, ERG20,* and *ERG28*. Ergosterol is the major fungal membrane sterol, and its biosynthesis is closely integrated with membrane biogenesis and fungal physiology. Because ergosterol metabolism is functionally linked to cellular iron availability, we next examined genes involved in iron and metal homeostasis. Strikingly, the *L. crispatus*-conditioned environment was associated with broad transcriptional remodeling of genes involved in iron acquisition and homeostasis (Figure 6D), including *CFL1, CFL2, CFL4, FET34, FRE9, FRE10, FRP1, FTH1, FTR1, HAP43, PGA7,* and *SIT1*, and showing a broad down-regulation of their expression. Several of these genes encode components of established *C. albicans* iron-acquisition systems. For example, *FTR1* encodes a high-affinity iron permease involved in reductive iron uptake, *FRE10* contributes to ferric reductase activity, and *SIT1* encodes a transporter responsible for utilization of ferrichrome-type xenosiderophores (22, 23). The downregulation of genes such as *SIT1* and *HAP43* is consistent with *C. albicans* sensing iron-replete conditions. Overall, the major transcriptional changes induced in *C. albicans* by prolonged exposure to the *L. crispatus*-conditioned environment are schematically summarized in Figure 6E.

Finally, we asked whether the transcriptional remodeling observed after prolonged exposure to *L. crispatus* was accompanied by changes in fungal morphology. This was particularly relevant because activation of DNA replication- and damage-checkpoint pathways has been directly linked to polarized and filamentous growth in *C. albicans*. Genotoxic stress that interferes with DNA replication or damages DNA can trigger filamentous growth, and Rad53 is required for this response (21, 24).

We therefore performed the same experimental conditions used for the RNAseq and monitored *C. albicans* morphology after 4, 8 and 24 h. Consistent with the other co-incubation experiments (Figure 3), in these slightly different conditions *L. crispatus* also markedly restricted fungal filamentation at 4 and 8 h, with fungal populations remaining predominantly in yeast or yeast/pseudohyphal forms. Upon further incubation, we discovered that this inhibition was transient. At 24 h, corresponding to the time point used for RNA-seq analysis, extensive filamentation was observed despite the continued presence of *L. crispatus* (Figure 7).

**Figure 7:**
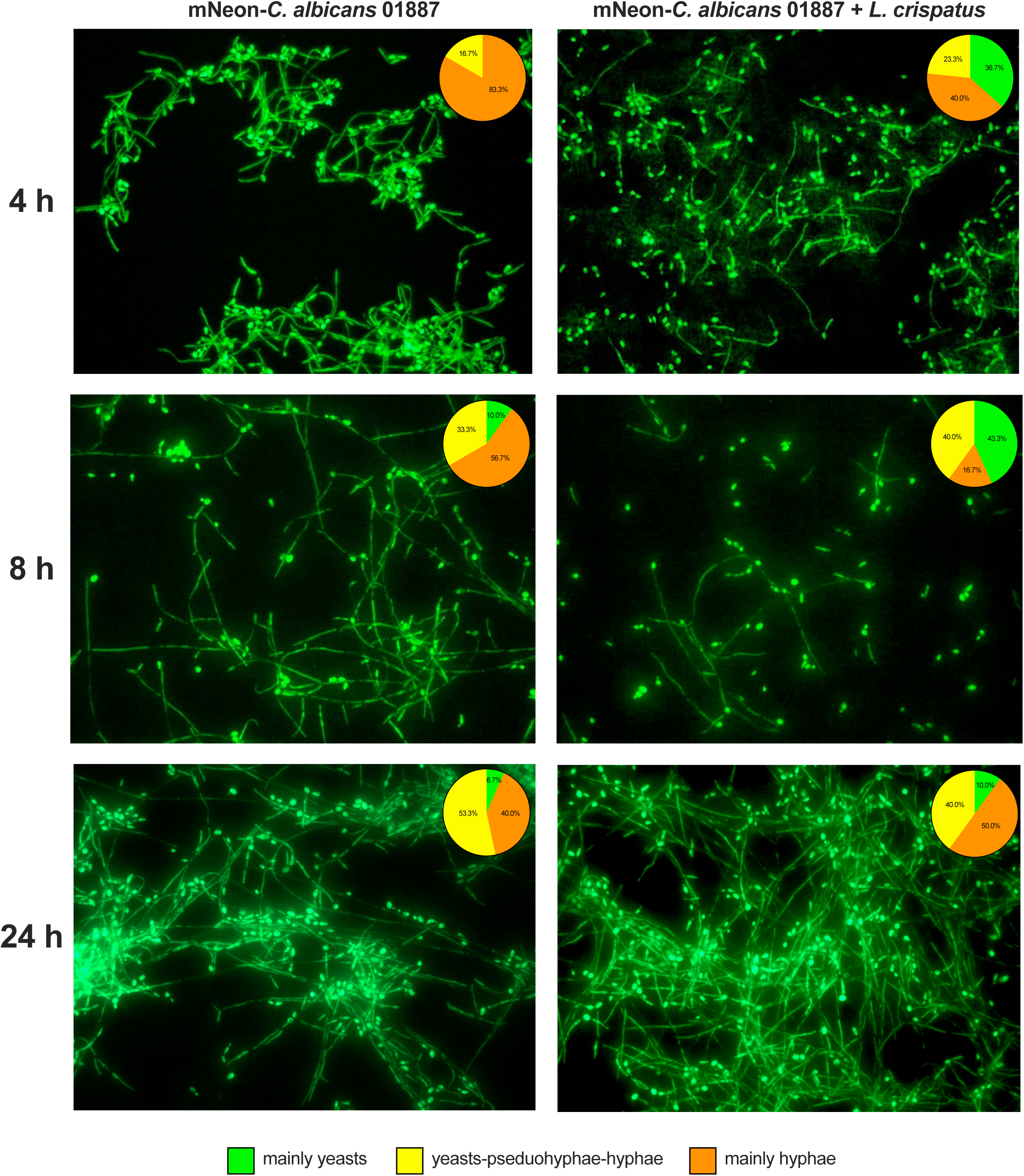
*Lactobacillus crispatus* transiently inhibits early hyphal formation by *Candida albicans* in a host cell–free, conditioned environment. Fluorescence microscopy analysis of mNeon-expressing *C. albicans* 01887 cultured alone or in a *L. crispatus*-conditioned environment at 4 h, 8 h, and 24 h. Representative images illustrate the temporal dynamics of fungal morphology in the absence of host cells. Pie charts summarize the distribution of fungal morphotypes at each time point, classified as predominantly yeast, mixed yeast-pseudohyphae-hyphae, or predominantly hyphal.

To validate the RNA-seq results, the experiments were repeated and the expression of representative genes was assessed by quantitative real-time PCR. Consistent with the transcriptomic data, qPCR analysis confirmed the up-regulation of *ALS3* and *ECE1* (filamentation markers), along with the down-regulation of the iron permease *FTR1* when *C. albicans* was cultivated with *L. crispatus* (Figure S4).

### The aCST I closely mirrors the human-CST I protective effect

To validate the protective effect of the aCST I, dominated by *L. crispatus*, we investigated whether it reflects the behavior of human CST I isolated from women in our *in vitro* infection model. Vaginal microbiota samples collected during clinical investigations were genetically analyzed and classified into CSTs. The bacterial species identified in such human samples are detailed in Table 2.

**Table 2:**
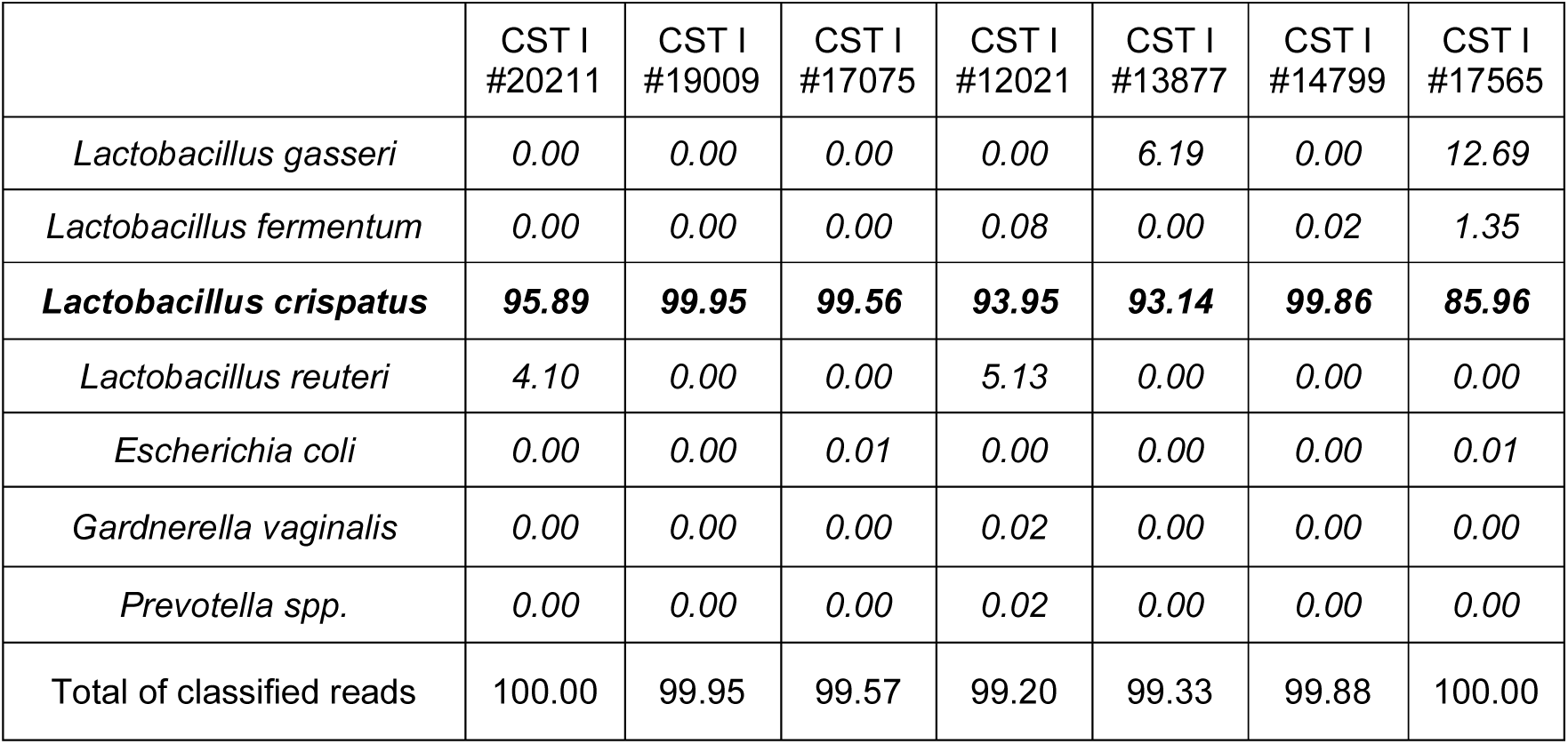
Relative abundance (%) of bacterial species identified in human CST I samples by full-length 16S rRNA sequencing.

|  | CST I #20211 | CST I #19009 | CST I #17075 | CST I #12021 | CST I #13877 | CST I #14799 | CST I #17565 |
|---|---|---|---|---|---|---|---|
| *Lactobacillus gasseri* | *0.00* | *0.00* | *0.00* | *0.00* | *6.19* | *0.00* | *12.69* |
| *Lactobacillus fermentum* | *0.00* | *0.00* | *0.00* | *0.08* | *0.00* | *0.02* | *1.35* |
| ***Lactobacillus crispatus*** | ***95.89*** | ***99.95*** | ***99.56*** | ***93.95*** | ***93.14*** | ***99.86*** | ***85.96*** |
| *Lactobacillus reuteri* | *4.10* | *0.00* | *0.00* | *5.13* | *0.00* | *0.00* | *0.00* |
| *Escherichia coli* | *0.00* | *0.00* | *0.01* | *0.00* | *0.00* | *0.00* | *0.01* |
| *Gardnerella vaginalis* | *0.00* | *0.00* | *0.00* | *0.02* | *0.00* | *0.00* | *0.00* |
| *Prevotella spp.* | *0.00* | *0.00* | *0.00* | *0.02* | *0.00* | *0.00* | *0.00* |
| Total of classified reads | 100.00 | 99.95 | 99.57 | 99.20 | 99.33 | 99.88 | 100.00 |

*Lactobacillus* abundance in CST I samples was quantified, and their capacity to counteract *C. albicans*-induced epithelial damage was assessed using the same *in vitro* protocol previously described and employed with the aHVMs. Seven human-derived CST I samples were tested. Notably, five of these CST I samples significantly mitigated epithelial disruption, whereas two exhibited no significant protective effect (Figure 8A). This variability suggests the existence of *L. crispatus* inter-strain differences that may influence the degree of host protection. Overall, the results obtained with human-derived CST I were consistent with those observed for the aCST I, supporting the validity of our artificial model of vaginal microbiota (Figure 8B).

**Figure 8:**
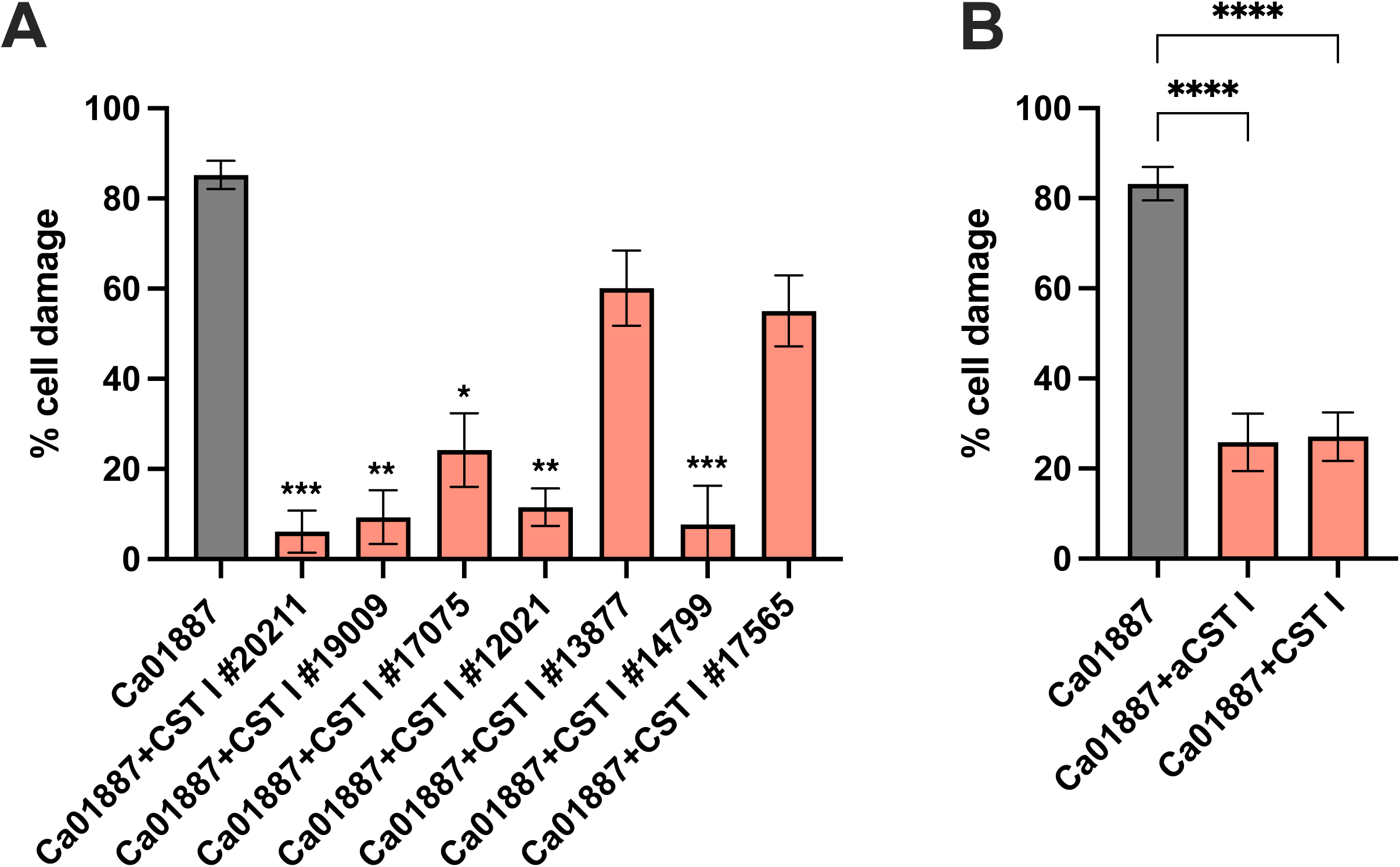
Human-derived CST I vaginal microbiota largely recapitulate the epithelial protective effect observed with the artificial CST I. (A) *C. albicans* 01887-induced epithelial cell damage during vaginal epithelial infection in the presence or absence of seven independent human-derived CST I samples. Epithelial damage was quantified as described in the Methods section. Data are shown as mean ± SEM of the percentage of cell damage from triplicate samples across three independent experiments. Statistical analysis was performed using one-way ANOVA followed by Fisher’s LSD multiple comparisons test. *p<0.05; **p<0.01; ***p<0.001. (**B**) Comparison of epithelial damage induced by *C. albicans* 01887 in the presence of the artificial CST I (aCST I) and human-derived CST I samples. Data shown in panel B are derived from experiments presented in Figures 2A and 8A. Statistical analysis was performed using one-way ANOVA followed by Fisher’s LSD multiple comparisons test. ****p<0.0001.

## DISCUSSION

The development of experimental models that capture both the compositional and functional features of the human vaginal microbiota is essential to disentangle the context-dependent nature of host-microbe and microbe-microbe interactions at the vaginal mucosa. To examine how distinct *Lactobacillus*-dominated communities influence *C. albicans* behavior and epithelial responses, we generated four artificial human vaginal microbiotas (aHVMs) dominated by *Lactobacillus* spp., modeled on the Community State Types (CSTs) described by Ravel et al. in healthy women (5). Using these CST-based artificial microbiota in a well-established *in vitro* VVC model, we show that protection from *C. albicans*-induced epithelial damage is not a generic property of *Lactobacillus*-dominated communities, but is most robustly and consistently observed in *L. crispatus*-dominated microbiota.

The protective capacity of *L. crispatus*-dominated aCST I in limiting *C. albicans*-induced epithelial damage was robust and reproducible, with results spanning from the laboratory reference strain SC5314 to multiple vaginal clinical isolates of *C. albicans* obtained from patients with vulvovaginal candidiasis. The substantial reduction of epithelial damage observed under these conditions highlights the ability of *L. crispatus*-dominated communities to preserve epithelial integrity during fungal challenge, consistent with the protective role attributed to CST I *in vivo* and underscoring the importance of host-microbiota interactions in shaping the outcome of fungal infection (25–27).

*L. crispatus* alone was sufficient to replicate the entire protective effect of aCST I, indicating that this species is sufficient for the epithelial protective activity observed. This finding aligns with prior *in vivo* and *ex vivo* data suggesting that *L. crispatus* plays a dominant role in preserving vaginal health, not only through lactic acid production and pH modulation (28, 29), but also via more complex immunomodulatory and antimicrobial functions (30). Our observations are consistent with others who have reported that some lactobacilli can antagonize *C. albicans* and clearly point to the protective effects of *L. crispatus* in the context of the human vaginal microbiota (12, 13, 31). However, the mechanistic bases are still unknown for *Lactobacillus*-mediated protection in the context of host-microbe interactions at the epithelial interface, in addition to any direct activity exerted by *Lactobacillus* spp. alone.

Given the robust epithelial protection conferred by aCST I, we next examined whether *Lactobacillus*-dominated communities also modulate the epithelial immune response, thereby influencing how vaginal epithelial cells react to fungal challenge. Co-infection with aCST I and aCST III significantly modulated epithelial immune responses. Vaginal epithelial cells challenged with *C. albicans* alone exhibited a marked induction of IL-1α, consistent with activation of epithelial inflammatory signaling (19, 32, 33). This response was further enhanced in the presence of aCST III, indicating an amplification of epithelial immune activation under these conditions, similar to what has been seen for some cytokines elicited from A431 cells (32).

Infection with *C. albicans* also resulted in a strong induction of IL-1 receptor antagonist (IL-1RA), a regulatory mediator that may attenuate IL-1R-dependent pro-inflammatory signaling from vaginal epithelial cells (19, 34–36). Notably, lower levels of IL-1RA were detected when epithelial cells were challenged with *C. albicans* in the presence of aCST I or aCST III, suggesting that *Lactobacillus*-dominated communities can modulate the balance between pro- and anti-inflammatory signals during fungal infection. Although the precise functional consequences of this modulation remain to be determined, these findings indicate that *Lactobacillus*-associated immune conditioning alters epithelial inflammatory regulation in response to *C. albicans*.

Analysis of epithelial responses to the aHVMs in the absence of fungal challenge revealed distinct baseline immunological profiles, similar to what has been published for multilayer air-liquid-interface vaginal epithelial cells (37). While aCST I alone induced moderate release of IL-1α, IL-1β, and IL-1RA in the absence of detectable epithelial damage, aCST III alone markedly increased IL-8 secretion, consistent with a pro-inflammatory epithelial state. Notably, *C. albicans* infection alone did not significantly stimulate IL-8 production, whereas co-exposure to *C. albicans* and aCST I resulted in a pronounced induction of IL-8. Some other lactobacilli enhance IL-8 and TNF⍺ release from vaginal cells, consistent with our finding that this phenomenon is *Lactobacillus* species-specific (32). This effect was not observed with aCST I alone, indicating that high IL-8 production by vaginal epithelial cells requires the simultaneous presence of fungal and bacterial signals. Importantly, *L. crispatus*-enhanced IL-8 secretion under these conditions was associated with reduced epithelial damage, suggesting that aCST I is associated with an inflammatory response that is not coupled to tissue injury. Finally, we found that *C. albicans* elicited HBD-2 production, which was dampened during co-infection with CST-I, -III and -V. This is consistent with the published effects of *C. albicans* and *L. crispatus* on HeLa epithelial cells, suggesting a conserved signaling pathway in different types of epithelial cells (11).

In contrast, the immune activation associated with aCST III, both alone and during co-infection with *C. albicans*, was not accompanied by epithelial protection. Artificial-CST III failed to limit epithelial damage induced by vaginal *C. albicans* isolates and was associated with amplified inflammatory responses. Together, these observations suggest that heightened epithelial immune activation in the absence of effective barrier protection may reflect a dysregulated host-microbe interaction, consistent with a potentially unfavorable role of *L. iners*-dominated communities during *C. albicans* vaginal infection.

To further investigate the mechanisms underlying the protective effect of aHVMs, we assessed whether the *Lactobacillus*-dominated communities could interfere with *C. albicans* adhesion to vaginal epithelial cells. Under simultaneous co-incubation conditions, none of the aHVMs significantly altered fungal adhesion, indicating that the reduced epithelial damage observed in the presence of aCST I cannot be attributed to impaired initial attachment of the fungus. This is similar to what has been seen for *C. albicans* antagonism by *L. rhamnosus* in gut epithelial cells (12). When vaginal epithelial cells were pre-colonized with aHVMs prior to fungal challenge, the aCST III significantly increased *C. albicans* adhesion, whereas aCST I, aCST II, and aCST V did not affect fungal attachment. This observation is consistent with previous clinical and experimental evidence linking *L. iners*–dominated microbiota to increased susceptibility to vaginal infections, further supporting the potential detrimental role of CST III upon *C. albicans* vaginal infection (2, 38).

In parallel, we evaluated the impact of aHVMs and individual *Lactobacillus* species on *C. albicans* filamentation, a key virulence trait associated with epithelial invasion and damage (39). Short-term co-incubation experiments revealed a general inhibition of hyphal formation in the presence of the aHVMs and the single *Lactobacillus* species, with the most pronounced effect observed with the aCST I. This early suppression of filamentation has been seen in other studies (13, 31, 32), is consistent with the reduced epithelial damage detected during co-infection and supports a role for *L. crispatus*-dominated communities in limiting the expression of fungal virulence traits at the epithelial interface. However, the lack of a direct correlation between the inhibitory effect on early fungal filamentation and the ability to prevent *C. albicans*-induced epithelial damage across different aHVMs suggests that protection is not solely determined by the early modulation of the yeast-to-hyphal switching program. Rather, our finding of late enhancement of filamentation in the presence of *L. crispatus* points to a more complex interaction in which *Lactobacillus*-dominated communities influence the outcome of infection through a longer-term combination of effects on fungal behavior and host-mediated responses.

Since *L. crispatus* is sufficient to reproduce the protective effect of aCST I in the epithelial infection model, we investigated whether and how *C. albicans* adapts to an environment conditioned by this species in the absence of host cells. To this end, we employed a host-free experimental setting in which *L. crispatus* was allowed to condition the culture environment before the introduction of *C. albicans*. This approach was designed to capture the fungal response to prolonged exposure to a *L. crispatus*-shaped niche independently of epithelial-derived signals, and should therefore be considered complementary, rather than directly equivalent, to the epithelial infection model.

Transcriptomic profiling of *C. albicans* in co-culture with *L. crispatus* revealed extensive remodeling of cell-cycle- and DNA-metabolism-associated programs in *C. albicans*. Increased expression of multiple genes involved in cell-cycle regulation, DNA replication, and chromosome segregation was accompanied by induction of genes associated with DNA-damage checkpoint signaling and DNA repair. Among these, *RAD53* and *DUN1* are particularly noteworthy. Rad53 is a central effector of the DNA-replication and DNA-damage checkpoints in *C. albicans*, while Rad53 and Dun1 contribute to DNA repair, maintenance of genome integrity, cell-cycle regulation, and adaptation to genotoxic stress (20, 21). The concomitant induction of additional genes involved in homologous recombination, mismatch repair, and other DNA-repair processes further supports the engagement of genome-maintenance pathways. Collectively, this transcriptional pattern raises the possibility that prolonged exposure to the *L. crispatus*-conditioned environment imposes a replicative and/or genotoxic challenge on *C. albicans*. However, because our analysis measures transcriptional responses and does not directly assess DNA lesions or checkpoint activation at the protein level, DNA damage itself cannot be inferred from these data.

Interestingly, the extensive transcriptional remodeling of cell-cycle- and DNA-replication-associated genes was accompanied by down-regulation of several genes of the ergosterol biosynthetic pathway, including *ERG3, ERG6, ERG9, ERG11, ERG20, ERG28*, and *ERG251*. This apparent divergence is noteworthy because sterols are major structural and functional components of fungal membranes and are required for the maintenance of membrane organization and cellular physiology (40). Thus, rather than reflecting a conventional proliferative transcriptional program, the concomitant remodeling of cell-cycle/DNA-replication pathways and repression of sterol biosynthesis may indicate an imbalance between cellular programs that would normally need to be coordinated during growth and adaptation. Intriguingly, genotoxic stress is associated with down-regulation of sterol biosynthesis in both *C. albicans* and *Candida glabrata* (the latter recently renamed *Nakaseomyces glabrata*), a more distantly related fungal pathogen (41, 42). Nonetheless, the down-regulation of *ERG* gene expression during co-culture, along with an up-regulation of iron acquisition genes (which is normally associated with increased sterol production), is an unexpected coincidence that suggests that co-culture of *C. albicans* with *L. crispatus* leads to divergent regulation of several interconnected metabolic signaling pathways.

The repression of sterol-biosynthesis genes may also be considered in the context of the extensive remodeling of iron-homeostasis pathways observed under the same conditions. Iron availability and ergosterol metabolism are functionally interconnected in *C. albicans*: experimental iron depletion has been shown to reduce cellular ergosterol content, alter *ERG11* expression, and modify membrane properties (43). In our dataset, prolonged exposure to the *L. crispatus*-conditioned environment altered the expression of multiple genes involved in iron acquisition and homeostasis, including components of the reductive iron-uptake system such as *FTR1* and *FRE10*, as well as genes involved in alternative iron-acquisition strategies. Ftr1 functions as a high-affinity iron permease and, together with ferric reductases including Fre10, contributes to reductive iron acquisition in *C. albicans* (23). The iron-acquisition machinery of *C. albicans* is highly dynamic and can be differentially regulated according to environmental iron availability, allowing the fungus to adapt to markedly different ecological niches (44). Accordingly, the simultaneous remodeling of iron-homeostasis pathways and repression of ergosterol biosynthesis suggests that prolonged exposure to *L. crispatus* substantially alters interconnected metabolic programs involved in fungal adaptation. However, because intracellular iron availability was not directly measured, these transcriptional changes should not be interpreted as evidence of either iron starvation or iron excess, nor do they establish a causal relationship between iron homeostasis and the observed repression of sterol biosynthesis.

The transcriptional remodeling of cell-cycle and DNA-damage-response pathways is also particularly relevant in light of the temporal changes in fungal morphology observed under the same host-free conditions. In *C. albicans*, perturbation of DNA replication and exposure to different genotoxic insults can induce polarized and filamentous growth through DNA-replication and DNA-damage checkpoint pathways. Notably, deletion of *RAD53* abolishes filamentous growth induced by several genotoxic stresses, establishing a functional connection between checkpoint signaling and stress-induced morphogenesis (24). Subsequent studies further demonstrated that Rad53 contributes to cell-cycle regulation and genotoxic-stress-induced polarized growth, whereas Dun1 participates in partially distinct aspects of the DNA-damage response (21). In our model, *L. crispatus* markedly restricted *C. albicans* filamentation during the early phase of interaction (4–8 h), whereas extensive filamentation emerged after prolonged exposure (24 h), corresponding to the time point at which the transcriptomic response was analyzed. This temporal shift suggests that the initial inhibition of morphogenesis is not maintained indefinitely and that *C. albicans* progressively adapts to the *L. crispatus*-conditioned environment. The coincidence between late filamentation and the transcriptional signature involving cell-cycle, DNA-replication, and DNA-repair pathways is particularly intriguing in light of the established ability of replication and genotoxic stress to trigger polarized growth in *C. albicans*. Nevertheless, our data do not establish that DNA damage or checkpoint signaling is responsible for the late filamentous phenotype, and this relationship should therefore be regarded as a mechanistic hypothesis requiring direct experimental validation.

Importantly, this late adaptive response should not be interpreted as evidence that *L. crispatus* enhances *C. albicans* pathogenicity. The transcriptional and temporal morphological analyses were performed in a host-free environment designed to investigate fungal adaptation to prolonged *L. crispatus* conditioning, whereas epithelial protection was assessed in a distinct co-infection model. Taken together, these findings highlight the strongly context-dependent nature of *Candida–Lactobacillus* interactions and indicate that fungal adaptations observed in the absence of host cells cannot be directly extrapolated to pathogenic outcomes at the epithelial interface.

In the last part of the study, we assessed whether the protective effect observed with the aCST I reflects the behavior of human vaginal microbiota in the presence of the host epithelium by evaluating CST I samples derived from healthy women using the same *in vitro* infection model. The comparison between artificial and human-derived CST I provides a validation of the aCST I model. Although variability was observed among individual human CST I samples, this heterogeneity did not abrogate the overall protective trend and may reflect strain-level differences within *L. crispatus*, with individual strains potentially differing in their capacity to establish and maintain the finely balanced host-microbe interactions required for epithelial protection. Importantly, despite this variability, the protective effect was largely preserved across human-derived CST I samples, supporting the translational relevance of our *in vitro* findings. Together, these observations underscore the potential of synthetic microbiota systems as experimental platforms for dissecting host-microbe interactions, screening probiotic candidates, and exploring personalized microbiota-based therapeutic strategies.

## CONCLUSION

In conclusion, we developed a CST-based artificial vaginal microbiota model that enables controlled investigation of *Candida*-microbiota-host interactions and, in the case of CST I, largely recapitulates the protective phenotype observed with human-derived vaginal microbiota. Our findings demonstrate that all *Lactobacillus*-dominated communities are not functionally equivalent in their interaction with *C. albicans*. While aCST III displayed potentially unfavorable features, including increased fungal adhesion following epithelial pre-colonization and immune activation not associated with effective epithelial protection, aCST I emerged as the most consistently protective community. This effect was largely attributable to *L. crispatus*, which markedly reduced *C. albicans*-induced epithelial damage, limited early fungal filamentation, and distinctly modulated epithelial immune responses without directly inhibiting fungal growth. At the same time, prolonged exposure to an *L. crispatus*-conditioned environment induced extensive transcriptional and morphological adaptation in *C. albicans*, highlighting the context-dependent nature of *Candida-Lactobacillus* interactions. Overall, these findings support a central role for *L. crispatus*-dominated communities in maintaining epithelial protection against *C. albicans* and establish CST-based artificial microbiota as a robust experimental platform for dissecting the functional complexity of the vaginal ecosystem.

## MATERIALS AND METHODS

### Microbial strains and growth conditions

Four reference strains of *Lactobacillus* were employed in the experimental procedures. *L. crispatus* (ATCC 33820), *L. gasseri* (ATCC 33323), *L. iners* (ATCC 55195) and *L. jensenii* (ATCC 25258) were stored in frozen stocks at -80°C. After thawing, *L. crispatus*, *L. gasseri* and *L. jensenii* were grown in liquid MRS medium (De Man, Rogosa and Sharpe, Oxoid LTD, England) and incubated at 37°C under anaerobic condition and in agitation for 24 h. *L. iners* was grown in 1685 NYC III medium and incubated at 37°C under anaerobic condition and in agitation for 48 h.

Four different *C. albicans* strains were used. These included the reference *C. albicans* SC5314 strain (ATCC MYA-2876) and three clinical isolates obtained from women with VVC described by Pericolini et al. (45) and here reported as Ca 01887, Ca 12635 and Ca 15980. A fluorescent Ca 01887 strain (mNeon-Ca 01887) was also included. Fungi were stored in frozen stocks at -80°C and, after thawing, were grown in liquid YPD medium (Yeast extract - Peptone - Dextrose, Scharlab S.L., Spain) and incubated at 37°C under aerobic conditions for 24 h. Microorganisms in the exponential growth phase were used in each experiment. A fluorescent derivative of the Ca 01887 clinical isolate was created as described (46, 47). The pENO1-NEON-NATR plasmid was NotI-linearized within the *ENO1* promoter segment before lithium acetate transformation into *C. albicans* strain Ca 01887 (48), followed by selection on 100 μg/ml nourseothricin (Werner Bioagents, Jena, Germany) for integration. Correct integration was confirmed with an upstream *ENO1* promoter forward primer (5’-TCCTTGGCTGGCACTGAACTCG-3’) and an mNeon unique reverse primer (5’-CATGAGTAGCTGGCAATGAAGC-3’), as well as by fluorescence microscopy and flow cytometry.

### Generation of the artificial Human Vaginal Microbiota (aHVM)

Based on the lactobacilli percentage of abundance in the four *Lactobacillus*-dominated CST described by Ravel et al. (5), four different aHVM were generated (CST I, CST II, CST III and CST V). Since tens of bacterial species harbor in the vaginal environment, the abundance of the four lactobacilli employed was normalized by maintaining the proportion between each *Lactobacillus* species within each CST. The percentage of lactobacilli abundance in each aHVM is detailed in Figure S1. After obtaining the lactobacilli cultures as described in the previous section, they were centrifuged at 3,500 rpm for 5 minutes. The supernatant was discarded and the pellet was resuspended in one milliliter of DMEM (Dulbecco’s Modified Eagle Medium, PAN Biotech, Aidenbach, Germany) supplemented with 2 mM L-glutamine (Euroclone SpA, Pero, Italy) and 5% FBS (Fetal Bovine Serum, SIGMA-Aldrich, Saint Louis, MO, USA). Subsequently, 100 µL of each *Lactobacillus* was deposited in a 96-well microplate (Costar 3595, Corning, USA) and optical density (OD) at the wavelength of 595 nm was determined by using a spectrophotometer (Sunrise, Tecan, Switzerland). Bacterial concentration was calculated employing standard curves previously built. Finally, each aHVM was generated in DMEM supplemented with 2 mM L-glutamine and 5% FBS and obtained by adding specific volumes from the four lactobacilli cultures, calculated using a specially designed spreadsheet. For each experimental replicate, aHVM were generated *de novo*, starting from the thawing of the four *Lactobacillus* species.

### Vaginal Epithelial Cells

The A-431 cell line from vaginal epithelial squamous cell carcinoma (ATCC CLR-1555) was employed. These cells were cultured in DMEM High Glucose (4.5 g/L) supplemented with L-glutamine (2 mM), penicillin (100 U/mL) (Euroclone SpA, Italy), streptomycin (100 μL/mL) (Euroclone SpA, Italy), ciprofloxacin (20 mg/mL) (Euroclone SpA, Italy) and FBS (10% or 5%). The cell line was kept viable by sub-culturing twice a week and incubated at 37 °C with 5% CO_2_.

### Establishment of A-431 epithelial cell monolayer and protocol of infection

Vaginal epithelial cell infections were performed using 24-well (Costar 3526, Corning, New York, NY, USA) or 96-well plates (Costar 3595, Corning, New York, NY, USA). A-431 cells (5 × 10^5^ cells/mL, 200 μL per well for 96-well plates, 1 mL per well for 24-well plates) were seeded then incubated overnight at 37 °C with 5% CO_2_. Before being infected, the epithelial cell monolayer was washed with Phosphate-Buffered Saline (PBS, Dutscher, Bernolsheim, France) warmed at 37 °C. Then, epithelial cells were infected with *C. albicans* and/or aHVM by using a Multiplicity of Infection (MOI, epithelial cell: microbe) of 1:5 and 1:50 respectively. Vaginal epithelial cells were simultaneously infected with aHVM (2.5×10^7^ CFU/mL) and *C. albicans* (2.5×10^6^ CFU/mL) in DMEM supplemented with 5% FBS. Then, the plate was incubated at 37°C and 5% CO_2_ for 24 hours. All experiments involving bacteria were performed in antibiotic-free medium.

### Assessment of vaginal epithelial cell damage

Epithelial cell damage was quantified after 24 hours of fungal and/or bacterial challenge by analyzing lactate dehydrogenase (LDH) release in the culture medium employing a commercially available kit (Roche, Basel, Switzerland) and following the manufacturer’s instructions. The percentage of cell damage was calculated as previously described (49).

### Lactobacilli and aHVM direct effect on *C. albicans* proliferation

To evaluate the direct effect of the individual *Lactobacillus* species and of the aHVMs on *C. albicans* growth capacity, Ca 01887 suspended in DMEM supplemented with 2 mM L-glutamine and 5% FBS (5×10^6^ CFU/mL) were incubated at 37°C + 5% CO_2_ in the presence of the aHVMs or the single *Lactobacillus* species (5×10^7^ CFU/mL). Sterile medium was used as a control condition. After 24 h of incubation, samples were collected, centrifuged (3,500 rpm, 5 min), serially diluted, and plated onto Sabouraud-Dextrose Agar supplemented with 50 mg/L chloramphenicol (Biolife Italiana Srl, Milan, Italy). Fungal growth in each experimental condition was quantified by CFU counting.

### Effect of aHVM on *C. albicans* adhesion to vaginal epithelial cells

*C. albicans* adhesion to the vaginal epithelial cells in the presence of aHVM was evaluated following two different protocols. First, A-431 cells seeded into a 24-well plate (5×10^5^ cell/mL) were simultaneously challenged with 500 µL of aHVMs (MOI 1:50, 2.5×10^7^ CFU/mL) and 500 µL of CaSC5314 (MOI 1:5, 2.5×10^6^ CFU/mL) for 2 hours at 37 °C + 5% CO_2_. Then, wells were gently washed with 1 mL PBS to remove non-adherent fungi and epithelial cells were lysed with 1 mL 0.2% Triton X-100 (Sigma Aldrich, St. Louis, MO, USA). Finally, samples were diluted and plated on Sabouraud-Dextrose Agar supplemented with 50 mg/L chloramphenicol. Adherent-*C. albicans* CFUs were obtained by counting the colonies. The % of adhesion was calculated considering the CFUs of the inoculum as 100% of adhesion. In the second protocol employed, vaginal epithelial cells were colonized with 500 µL of aHVMs (MOI 50) for 22 hours. Then, 500 µL of *C. albicans* (MOI 5) were added into the wells and incubated at 37°C + 5% CO_2_ for further 2 hours. Adherent fungal burden was quantified as described above.

### Effect of aHVM and lactobacilli on *C. albicans* hyphal formation during co-incubation

The impact of *Lactobacillus* species on the ability of *C. albicans* to form hyphae was evaluated by a 4-hour co-incubation of the fungus and lactobacilli both individually and in combination within the aHVM. Experiments were performed by using Lab-Tek II chamber slide wells (Nalge Nunc International, Naperville, IL, USA). One hundred microliters of Ca01887 (5×10^6^ CFU/mL) in DMEM supplemented with 2 mM L-glutamine and 10% FBS was seeded into the wells together with 100 µL of *Lactobacillus* or aHVM (5×10^7^ CFU/mL) in DMEM + 2 mM L-glutamine and 10% FBS and incubated at 37°C + 5% CO_2_ for 3 hours and 45 minutes. Ca01887 incubated with DMEM + L-glutamine and 10% FBS was used as a control sample. After incubation, 40 µL of 1% Uvitex 2B fluorescent dye (Polysciences, Inc, PA, USA) was added to each well and the chamber slide incubated at 37°C + 5% CO_2_ for further 15 minutes. Uvitex 2B fluorescent dye stained in blue all the *Candida* cell wall. Subsequently, wells were gently washed twice with 200 µL of PBS warmed at 37°C (5 minutes/wash) and samples fixed through 1% paraformaldehyde (200 µL/well, 30 minutes of incubation). Lastly, wells were washed twice with 200 µL of cold PBS (4°C) and allowed to dry. The chamber slide system was disassembled by removing the plastic walls of the wells and the slide surface was treated with ProLong Gold Antifade Reagent (Molecular Probes, Invitrogen, St. Louis, Mo, USA) in order to suppress photobleaching and preserve the signals of fluorescently labeled target molecules. The fluorescent fungi were visualized by epifluorescence microscopy on a Nikon Eclipse 90i (Nikon Instruments, Tokyo, Japan). Yeast cells and hyphal segments were counted (at least 3 fields for each experimental condition) and the percentages of yeasts and hyphal fragments in each sample were calculated.

### Quantification of IL-1α, IL-1β, IL-1RA, IL-8, and HBD-2 production after *C. albicans* infection in the presence or absence of aHVM

The production of IL-1α, IL-1β, IL-1RA, IL-8, and HBD2 by A-431 cell monolayers was analyzed after 24 h of *C. albicans* infection in the presence or absence of aHVMs by ELISA (IL-1α: PeproTech, Thermo Fisher Scientific, Waltham, MA, USA; IL-1β, IL-1RA, and IL-8: Invitrogen, St. Louis, MO, USA; HBD-2: Elabscience, Houston, TX, USA), according to the manufacturers’ instructions. In addition, cytokine production was also evaluated in A-431 cells colonized for 24 h with the aHVMs alone, in the absence of *C. albicans*.

### RNA sequencing

Five hundred microliters of an *L. crispatus* suspension (5×10⁷ CFU/mL) in DMEM supplemented with 2 mM L-glutamine and 5% FBS were dispensed into wells of a 24-well plate and incubated for 24 h at 37 °C in the presence of 5% CO₂. Wells containing sterile culture medium served as controls. Following this incubation period, 500 µL of Ca01887 prepared in fresh medium (5×10⁶ CFU/mL) were added to each well. Plates were subsequently maintained under the same culture conditions for 24 h. After incubation, samples were collected, centrifuged (3,500 rpm, 5 min), resuspended into RNALater (SIGMA-Aldrich, Saint Louis, MO, USA) and frozen until their processing. RNA was isolated with a protocol modified from the Qiagen RNeasy Mini Kit. Samples were resuspended in RLT buffer + 1% β-mercaptoethanol + 600 μl of 25:24:1 phenol:chloroform:isoamyl alcohol + 300 μl of 0.5mm zirconia beads (RPI International), shaken on a beadbeater (BioSpec MiniBeadBeater-16 Model 607) for 3 minutes at 4C at 50 hz. Samples were centrifuged in a microcentrifuge at 21,000xg for 8 minutes at 4C, then 550 μl of supernatant was transferred to a new tube with 550 μl of 70% ethanol and mixed. This was then added to an RNeasy spin column. The kit protocol was then followed, ending in an elution with 40 μl of RNase-free water. RNA concentration was quantified by Nanodrop, then sent to Quick Biology, Inc. (Monrovia, CA) for RNA sequencing. At Quick Biology Inc., the RNA-Seq library was prepared using the KAPA Stranded mRNA Hyperprep Kit with polyA selection and an insert size range of 201-300 bp (KAPA Biosystems, Wilmington, MA), with 250 ng of total RNA as input. Final library quality and quantity were assessed using the Agilent 4200 TapeStation and the Qubit 3.0 Fluorometer (Thermo Fisher Scientific Inc., Waltham, MA). Sequencing was performed with 150 bp paired-end reads on the Illumina Novaseq X plus platform (Illumina Inc., San Diego, CA).

Raw FASTQ files were processed using the nf-core/rnaseq pipeline (v3.14.0). This pipeline is described on the following URL https://doi.org/10.5281/zenodo.1400710 and described in (50). Ribosomal RNA reads were removed using SortMeRNA prior to alignment. Reads were aligned to the *Candida albicans* SC5314 reference genome (assembly ASM18296v3, Ensembl Fungi Release 59; GCA_000182965.3) using STAR, and gene-level read counts were quantified using Salmon in alignment-based mode. A merged gene counts matrix was used for downstream analysis.

Read counts per gene were analyzed using R/DESeq2 (51) to examine the correlation of read counts per gene across samples, and test for differentially expressed genes. Poorly expressed genes, those with fewer than 10 mapped reads across all samples, were removed from the analysis. Read counts of genes for triplicate samples were highly correlated by principal components analysis. Next, gene expression among triplicates of the *C. albicans* + *L. crispatus* samples were compared to triplicates of *C. albicans* alone samples, using R/DEseq2 and a false discovery rate (FDR) of <0.01.

A total of 622 fungal genes were found differentially expressed when *C. albicans* was cultivated with *L. crispatus* (Sheet “DGE filtered log2 FC 1.5” in Table S1). Differentially expressed genes (DEGs) were selected based on a multiple comparisons-adjusted p-value (pAdj) < 0.05 and an absolute log_2_ fold change > 1.5. The list of DEGs was used as input for functional enrichment analysis using STRING (v12.0), focusing on Gene Ontology (GO) biological processes (“Enriched GO-terms” in Table S1). Enriched biological processes were grouped into broader functional categories (macro-processes) based on biological relevance (“GO-term Clustering” in Table S1). For each macro-process, the associated genes were extracted from the STRING output and combined into gene sets. To visualize expression patterns across samples in Figure. 6, raw count data were imported into R (v4.6.0) and normalized using the variance stabilizing transformation (VST) implemented in DESeq2. This transformation stabilizes the variance across the range of mean values and allows comparison across samples (51). VST-transformed values were then scaled on a per-gene basis (row-wise Z-score transformation) to highlight relative expression differences across samples (“VST Z-score All” in Table S1). Heatmaps were generated using scaled expression Z-scores of the selected gene sets corresponding to each macro-process, displaying expression profiles across biological replicates. Color intensity represents relative expression levels (Z-score), where blue indicates higher expression and white indicates lower expression relative to the gene-specific mean.

### Data availability

Gene expression data and sequence data are accessible at the NCBI Gene Expression Omnibus under accession no. GSE207081. To review GEO accession GSE303310: Go to https://nam02.safelinks.protection.outlook.com/?url=https%3A%2F%2Fwww.ncbi.nlm.nih.gov%2Fgeo%2Fquery%2Facc.cgi%3Facc%3DGSE303310&data=05%7C02%7Ccnobrega%40mdibl.org%7Ce2122710268a4ea7840608df29336b12%7C2dd2ec8b30534918ac5886eed5446f48%7C0%7C0%7C639274972968130961%7CUnknown%7CTWFpbGZsb3d8eyJFbXB0eU1hcGkiOnRydWUsIlYiOiIwLjAuMDAwMCIsIlAiOiJXaW4zMiIsIkFOIjoiTWFpbCIsIldUIjoyfQ%3D%3D%7C0%7C%7C%7C&sdata=xgUmtyJ6V3ahIKfkqCN1dL%2FyJxTgFwUAsNGqHULxZKA%3D&reserved=0

Enter token apkxmaqqpxmldet into the box

### Quantitative-PCR

Five hundred microliters of an *L. crispatus* suspension (5×10⁷ CFU/mL) in DMEM supplemented with 2 mM L-glutamine and 5% FBS were dispensed into wells of a 24-well plate and incubated for 24 h at 37 °C in the presence of 5% CO₂. Wells containing sterile culture medium served as controls. Following this incubation period, 500 µL of Ca 01887 prepared in fresh medium (5×10⁶ CFU/mL) were added to each well. Plates were subsequently maintained under the same culture conditions for 24 h. After incubation, samples were collected, centrifuged (3,500 rpm, 5 min), resuspended into RNALater (SIGMA-Aldrich, Saint Louis, MO, USA) and frozen until their processing. Cell pellets were shipped in RNAlater and centrifuged at 3,000xg for 10 minutes to remove the RNAlater. The supernatant was discarded, and pellets were retained for RNA extraction. Samples were homogenized by bead beating with 0.5 mm zirconia beads in lysis buffer consisting of RLT buffer (from Qiagen RNeasy Mini Kit) supplemented with 1% β-mercaptoethanol and phenol:chloroform:isoamyl alcohol (25:24:1). Homogenization was performed for 5 mins at 4°C using MiniBeadBeater-16 (Biospec Model 607). Following mechanical disruption, lysates were centrifuged at maximum speed for 8 min at 4°C in a benchtop microcentrifuge. The aqueous phase was carefully collected and mixed with equal volume of 70% ethanol. RNA was purified using RNeasy spin columns (Qiagen) according to the manufacturer’s instructions and eluted from the spin columns with 25-40 μL of RNAse-free water. Complementary DNA (cDNA) was synthesized using the iScript cDNA synthesis (Bio-Rad) kit according to the manufacturer protocol. RT–qPCR was performed using SsoAdvanced SYBR Green Supermix (Bio-Rad) in a 10 μl reaction containing 1 μl cDNA and a 0.3 μM primer. ACT1 was used as control gene. Reactions were run on a CFX96 Real time system, C1000 touch thermal cycler (Bio-Rad). Relative gene expression was calculated by 2−ΔΔCt. Primers (Integrated DNA Technologies) used are the following (5’-3’): *ACT1* (Fw: TGCTGAACGTATGCAAAAGG, Rv: TGAACAATGGATGGACCAGA, Hua et al. (52)); *ALS3* (Fw: CCGGTTTCATCTGAATCATTTAGTT, Rv: ACGACAAGGTGTACGAATTAACATCT, Deng et al. (53)); *ECE1* (Fw: CAGAGCTGTTGACACAGC C, Rv: CACCAGTGGCAACACGAGC, Roselletti et al. (54)); *FTR1* (Fw: TCCAGCCACCTCTTTCCC, Rv: GAACAAACCAGCAGCAATCA, Dai et al. (55)).

### Temporal effect of a *L. crispatus*-conditioned environment on *C. albicans* filamentation

To assess whether a *L. crispatus*-conditioned microenvironment temporally affects *C. albicans* hyphal formation, 500 µL of *L. crispatus* suspension (5×10⁷ CFU/mL) prepared in DMEM supplemented with 2 mM L-glutamine and 5% FBS were seeded into individual wells of a 24-well plate and incubated for 24 h at 37 °C with 5% CO₂. Wells containing sterile medium alone were used as controls. After incubation, 500 µL of mNeon-Ca01887 suspended in fresh medium (5×10⁶ CFU/mL) were added to each well. Plates were then incubated for an additional 4, 8, or 24 h under the same conditions. At each time point, fungal cells were recovered from each well and centrifuged at 3,500 rpm for 5 min. After removal of the supernatant, pellets were resuspended in 100 µL of PBS. Samples were analyzed by fluorescence microscopy (Nikon Eclipse 90i, Nikon Instruments, Tokyo, Japan). For each experimental condition, ten representative images were acquired, and fungal morphology was classified as “mainly yeast”, “mainly hyphae”, or “hyphae-pseudohyphae-yeast” when all morphotypes were present in the same field of view without a clear predominance.

### Isolation of lactobacilli from clinical samples

Vaginal samples were collected using a sterile swab with liquid transport medium (cliniswab DS 321/SG, APTACA, Canelli, Italy) by performing a single gentle 360° rotation of the swab against the vaginal wall. Upon arrival at the microbiology laboratory, vaginal swabs were resuspended in sterile saline solution (0.9% NaCl) to obtain homogenized clinical samples. Each sample was plated onto Rogosa Agar and incubated at 37 °C for 4 days under microaerophilic conditions. Following visible growth, colonies were Gram-stained. Colonies exhibiting *Lactobacillus*-like morphology were used to prepare glycerol stocks in a 1:1 mixture of Brain Heart Infusion (BHI, Sigma Aldrich) broth and sterile glycerol. The glycerol stocks were then stored at -80 °C for long-term preservation.

### Species-level identification of lactobacilli and Community State Type classification

Two complementary approaches were employed for bacterial identification and vaginal microbiota characterization. First, DNA was extracted from bacterial isolates obtained on Rogosa Agar and subjected to 16S rRNA gene sequencing to confirm species-level identification. In parallel, DNA was extracted directly from the corresponding vaginal swab suspensions and subjected to 16S rRNA gene sequencing to characterize the overall microbial composition and enable a more accurate classification of vaginal Community State Types (CSTs). For both approaches, the complete 16S rRNA gene was amplified using the ONT 16S Barcoding Kit (Oxford Nanopore Technologies, UK), with V1-V9 primers 27f (AGAGTTTGATCMTGGCTCAG) and 1492r (CGGTTACCTTGTTACGACTT). The reaction mix was set as follows: template DNA (10 ng), 25 μL 2X LongAmp HotStart Taq, 1 μL of unique barcode and nuclease free water up to a final reaction mix volume of 50 μL. Initial denaturation occurred at 95°C for 1 min, followed by 25 cycles of 95°C/20 s, 55°C/30 s and 65°C/2 min. Final annealing occurred at 65°C for 5 min. Barcoded amplicons were cleaned up using 30 μL AMPure XP beads (Beckman Coulter, United States), according to the manufacturer’s instructions for use in tubes, and measured by Qubit hsDNA BR Assay Kit using Qubit (Thermo Fisher Scientific, USA). To prepare the library for sequencing, pooled DNA (50 ng/sample) was combined with 0.5 μL RAP (from respective barcoding kits), 34 μL sequencing buffer and 25.5 μL loading beads, and 4.5 μL nuclease free water. The libraries were loaded and sequenced on ONT flow cells (FLO-MIN106, R9.4.1), fitted to the MinION™ Mk1C, as per the manufacturer’s instructions. MinKNOW software (version 22.12.7) was used for raw data collection. Sequencing ran until each barcoded sample reached at least ∼40,000 reads.

#### NGS data analysis workflow

Basecalling was performed with the Guppy agent integrated into the EPI2ME software (version 3.6.2, ONT), and FAST5 files were converted to FASTQ files. Barcodes were trimmed, and sequences were filtered to include only those with a q-score ≥ 9. The output FASTQ files were uploaded to EPI2ME using the EPI2ME-16S workflow, with a minimal accuracy level of 77%. The cloud-based EPI2ME workflows include demultiplexing, quality control, and taxonomic assignment using the BLAST algorithm. In this workflow, the Reference Sequence database used for taxonomic assignment is built by the National Center for Biotechnology Information (NCBI).

#### Community State Type classification

Based on the species identified from the cultured *Lactobacillus* isolates by full-length 16S rRNA gene sequencing, samples were categorized as follows: CST I: *Lactobacillus crispatus* as the sole or predominant species; CST II: Predominance of *Lactobacillus gasseri*; CST I/II: Mixed predominance of *L. crispatus* and *L. gasseri*; CST NA: Predominance of *Lactobacillus* species not listed above; CST IV: Absence or low abundance of *Lactobacillus* species. For samples from which lactobacilli were not isolated because of their absence, the commercial qPCR kit Bacterial Vaginosis Real-TM Quant was used, detecting *Gardnerella vaginalis, Atopobium vaginae, Lactobacillus spp.* (Sacace Biotechnologies, Como, Lombardia,, Italy). Additionally, the commercial qPCR kit ProstateScreen Real-TM was used, detecting *Escherichia coli, Enterobacter/Klebsiella, Proteus spp., Serratia spp., Pseudomonas aeruginosa, Enterococcus faecium/faecalis, Staphylococcus aureus, and Streptococcus spp.* (Sacace Biotechnologies, Como, Lombardia, city, if any state, Italy). All the amplification and PCR product detection was performed by the CFX96™ instrument (Bio-Rad, Hercules, California, city, if any state, USA).

### Ethics approval

The study was approved by the Institutional Review Board of the IRCCS Burlo Garofolo, Trieste, Italy (IRB-BURLO 03/2023 27.04.2023); all of the experiments were conducted according to the principles stated in the Declaration of Helsinki.

### Statistical analysis

Statistical analyses were performed with GraphPad 10 (Prism). Normal distribution of data was tested by Shapiro-Wilk test. Statistical differences between groups were assessed by the two-tailed Student’s *T*-test and one-way analysis of variance (ANOVA) followed by Tukey’s multiple-comparison test or by the nonparametric Mann-Whitney U test and Kruskal-Wallis test, followed by Dunn’s multiple-comparison test. The specific test used for each comparison is detailed in the corresponding figure legend. A p-value of 0.05 was considered significant. Significance throughout the figures is indicated as follows: *p < 0.05; **p < 0.01; ***p < 0.001 and ****p < 0.0001.

---

**Figure S1:**
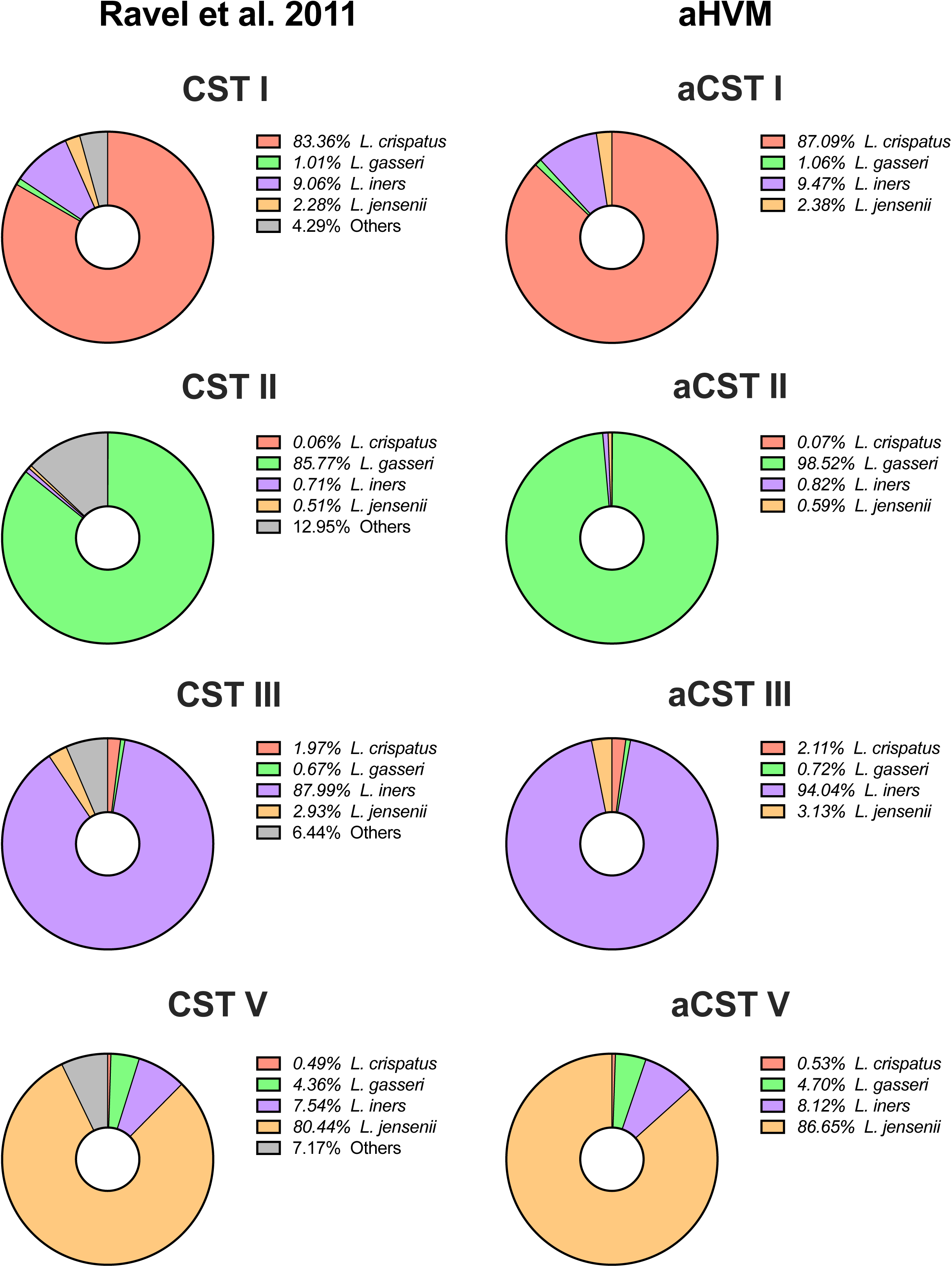
Detailed composition of *Lactobacillus*-dominated Community State Types in human-derived and artificial vaginal microbiota. Specific relative abundance (%) of *Lactobacillus crispatus*, *L. gasseri*, *L. iners*, and *L. jensenii* in human-derived CSTs (**A**) and corresponding artificial-CSTs (aCSTs) (**B**). Human CST data were derived from Ravel et al. (5).

**Figure S2:**
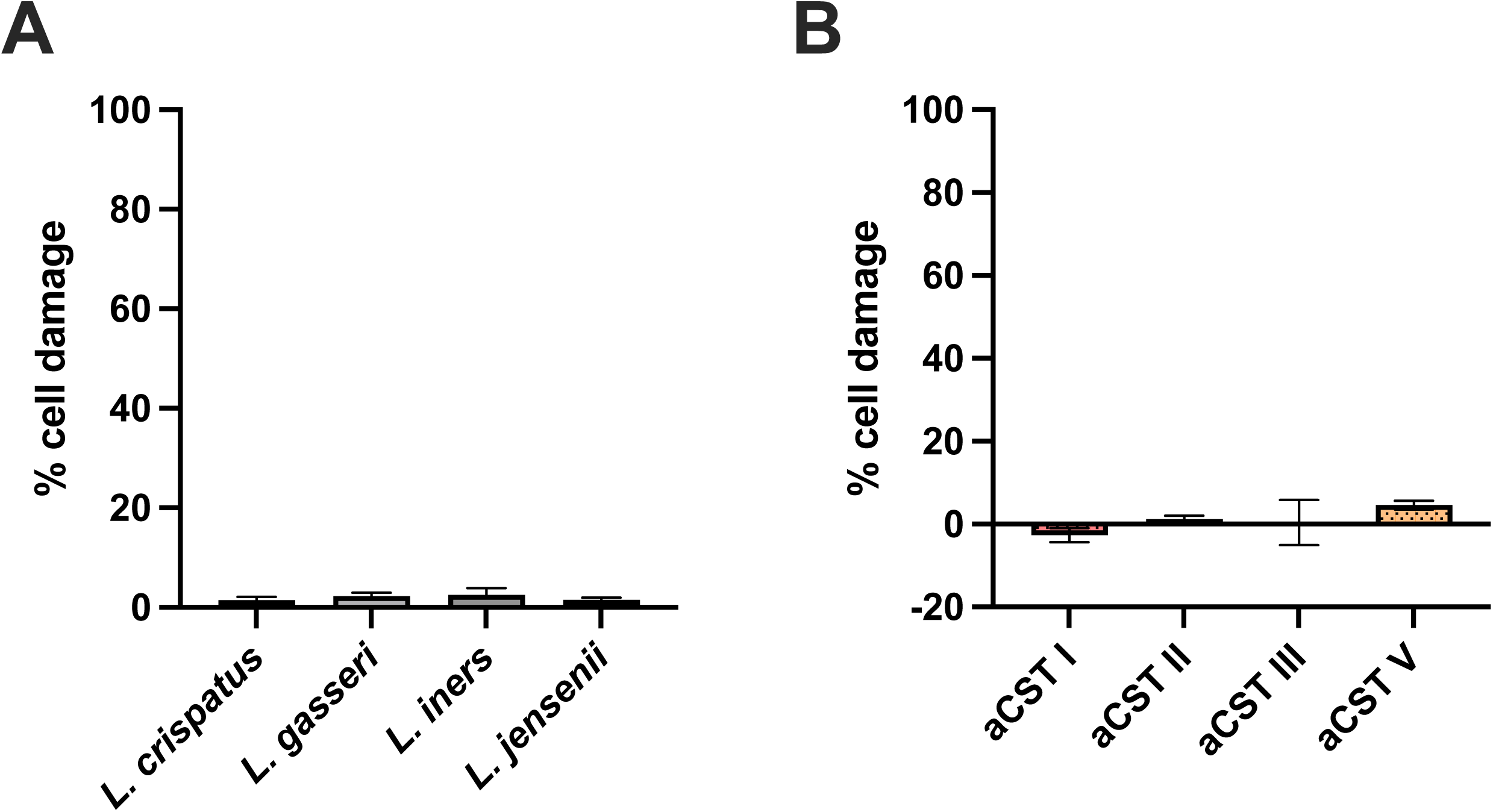
Analysis of *Candida albicans* filamentation in the presence of individual *Lactobacillus species* or artificial vaginal microbiota. Percentage of hyphal fragments quantified by fluorescence microscopy after UVITEX 2B staining following 4 h of co-culture. Data represent the mean ± SEM from three independent experiments. Statistical analysis was performed using one-way ANOVA followed by Fisher’s LSD multiple comparisons test. Asterisks indicate statistically significant differences between *C. albicans* monocultures and co-culture conditions. **p<0.01; ***p<0.001; ****p<0.0001.

**Figure S3:**
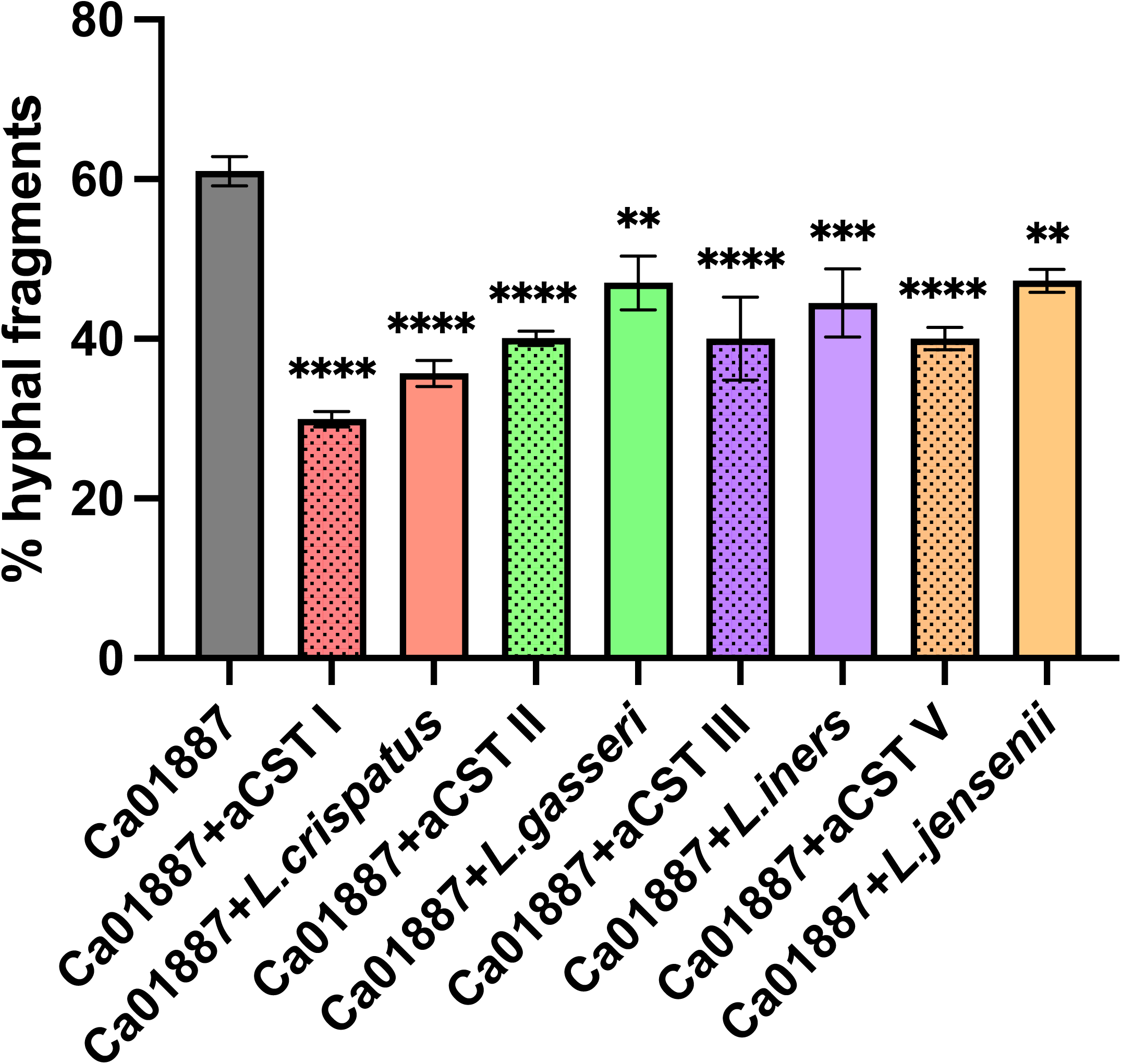
Vaginal epithelial tolerance to individual *Lactobacillus* species and artificial human vaginal microbiota (aHVMs). Epithelial cell damage after 24 h colonization with individual *Lactobacillus* species (*L. crispatus*, *L. gasseri*, *L. iners*, or *L. jensenii*) or with aHVMs. Epithelial damage was quantified by measuring LDH release into the culture medium. Data are shown as mean ± SEM of the percentage of cell damage from triplicate samples across three independent experiments. Data shown in panel B correspond to control conditions included in the experiments presented in Figures 2 and 6.

**Figure S4:**
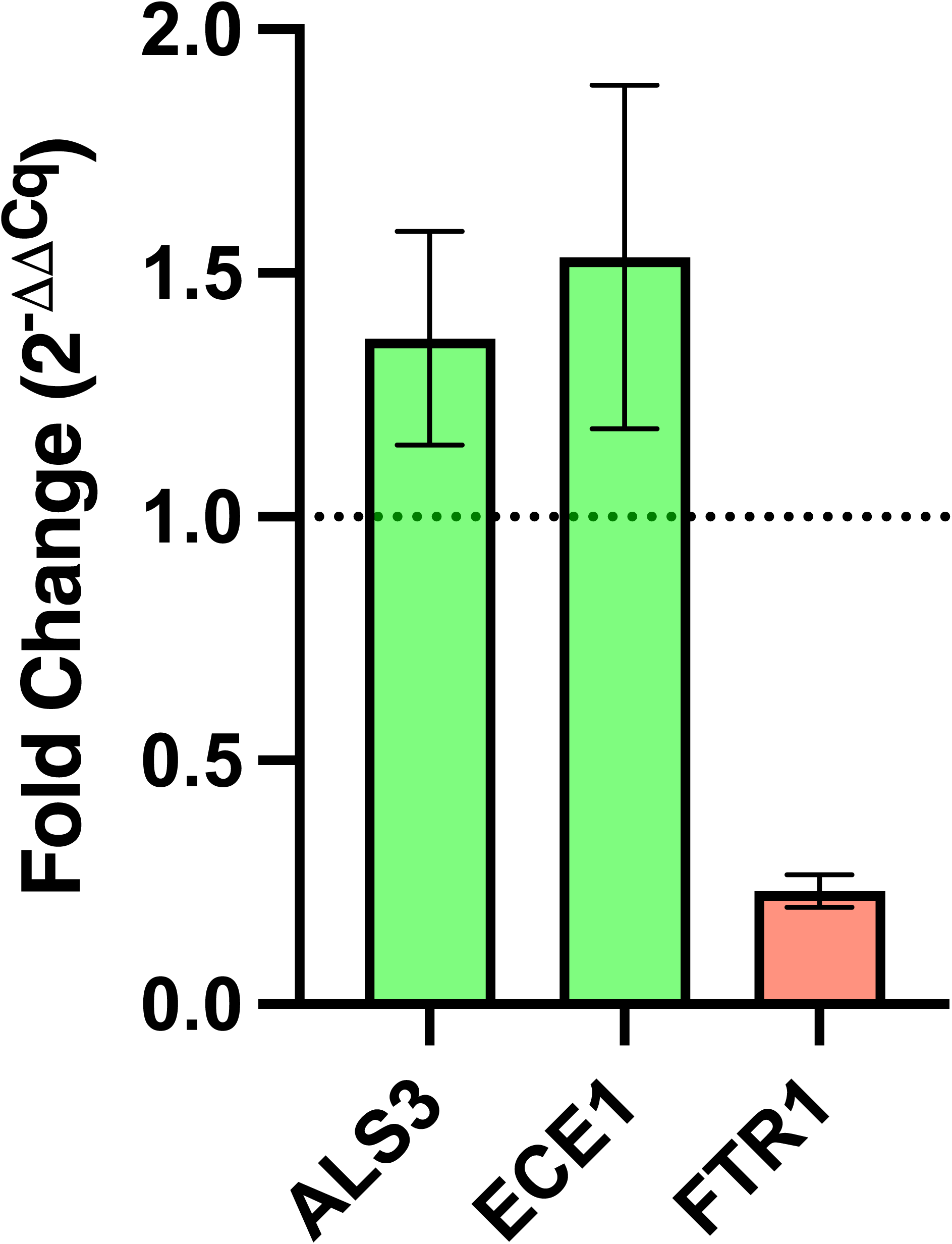
qPCR validation of selected transcriptional changes identified by RNA sequencing in *Candida albicans* exposed to a *Lactobacillus crispatus*-conditioned environment. Expression of *ALS3*, *ECE1*, and *FTR1* was assessed by quantitative real-time PCR in *C. albicans* following prolonged exposure to an *L. crispatus*-conditioned environment and compared with fungal monoculture. qPCR analysis confirmed the increased expression of *ALS3* and *ECE1* and the decreased expression of *FTR1*, consistent with the transcriptional changes identified by RNA sequencing. Data are expressed as 2^−ΔΔCq^ relative to the *ACT1* control and shown as mean ± SEM from three independent experiments.

**Table S1: RNAseq analysis.** Sheet 1 shows the initial DESeq2 analysis. Sheet 2 shows only those genes with a padj value <0.05 and absolute log2 fold-change >1.5. Sheet 3 shows which Biological Process GO-terms were enriched. Sheet 4 groups those GO-terms into clusters of related biological function. Sheet 5 presents the normalized transcriptional data used for heatmap generation.

## Funding

This work was supported by University of Modena and Reggio Emilia: FAR Mission Oriented 2022 (CUP E93C22000800007, PI Eva Pericolini) and FAR departmental 2024 (CUP E93C24000490005, PI Andrea Ardizzoni), FAR departmental 2025 (CUP E93C25000360005, PI Eva Pericolini) and by the Italian Ministry of Health, through the contribution given to the Institute for Maternal and Child Health IRCCS Burlo Garofolo, Trieste, Italy (Grant ID SD n. 07/23). This work was also supported by NIH 1R01AI189500-01A1 to RTW and EP. RTW is a Burroughs Wellcome Fund Investigator in the Pathogenesis of Infectious Disease.

## Author contributions (CRediT)

Conceptualization and Data curation: EP, RTW, LS; Formal analysis: LS; Investigation: LS, NP, GC, GD; Methodology: LS, EP, RTW, MC, KS, NZ, FDS, JHG, CN, JHF; Project administration: EP; Resources: EP, RTW, AA, MC; Software: JHG, JHF, RTW; Supervision: EP, RTW, MC, FDS, AA; Validation: LS, EP, RTW; Visualization: LS, EP; Writing – original draft: LS, EP, RTW, AA; Writing – review & editing: LS, EP, RTW, AA, CM, PM, CS, RI.

